# Environmental exposure and colony history jointly shape the skin microbiome of rewilded laboratory mice

**DOI:** 10.64898/2026.12.25.776502

**Authors:** Seokyoon Chang, Min Jin Lee, Sean Conlan, Clay Deming, Qiong Chen, David A. Chang van Oordt, Natalie Wong, Peyton Smith, Jonathan Lee, Zehao Wu, Anna Chittenden, Jenny Hua, Chloe Li, Joanne E. Konkel, Shruti Naik, Julia A. Segre, Andrea L. Graham

## Abstract

The skin is the body surface in most direct contact with the environment and is continuously shaped by its variation. Yet laboratory mice are housed in conditions that eliminate this exposure, and their skin microbiome is implicitly assumed to be stable and uniform and is rarely treated as an experimental variable. We asked how the skin bacterial and fungal communities of isogenic mice respond when environmental exposure is restored, and whether that response reproduces across independent cohorts. We released three cohorts of C57BL/6J mice into outdoor enclosures across two summers, with cagemates held indoors under outdoor-matched climate and light as controls. We then swabbed ear skin pre-release and four weeks post-release. Rewilding reshaped bacterial composition, with consistent gains of Actinomycetota and Pseudomonadota across all cohorts. Rewilding also shaped fungal colonization, which is often scarce in conventional laboratory mice but increased after release, dominated by the xerotolerant genus *Wallemia*. However, cohort also explained the variation in bacteria and fungi, and many taxa acquired outdoors were specific to a single cohort. These results indicate that the skin microbiome of inbred laboratory mice is affected by both colony history and subsequent environmental exposures: rewilding supplies more microbes, but the communities that assembled differed among cohorts. The mouse skin microbiome should therefore be treated as a dynamic experimental variable, shaped by colony source, cohort, and housing environment.

## INTRODUCTION

The skin is the largest organ and most exposed surface, in continuous physical exchange with the external world [1, 2]. Although generally dry and nutrient-poor, it supports diverse bacterial and fungal communities, and their composition reflects that exchange [1, 3, 4]. Humans, for example, exchange microbes with their living environment [5]: co-habitation homogenizes their skin communities [6, 7], and direct contact with natural substrates such as soil or plants transfers microbes onto skin within hours to weeks [8–10]. Urbanized environments reduce bacterial transfer from natural substrates [11, 12] while increasing contact with housing materials, antimicrobials and cleaning products [13]. Therefore, the skin community is in part a record of the host’s cumulative environmental exposures, or its exposome [14].

The exposome, however, has been largely ignored in the skin microbiome of “model mammals” such as specific-pathogen-free (SPF) laboratory mice. SPF mice are stripped of most of the exposures that normally shape skin communities: they never contact soil, vegetation, precipitation, airborne spores, or conspecifics beyond their cage. Outdoor release of inbred laboratory mice, or “rewilding,” is an established way to reintroduce natural exposures while holding host genetic background constant [15] — in contrast to comparisons of wild and laboratory populations, in which genotype covaries with environment [16]. Rewilded mice experience natural weather, soil, and vegetation, and exhibit behaviors that alter microbial contact: burrowing, foraging on plants, seeds, and insects, and interacting around shared shelters [17, 18]. Previous work on rewilded mice found that these exposures reshape immune phenotypes and gut bacterial and fungal communities [19–23]. However, although the skin is the site in most direct contact with the environment, no rewilding study has thus far characterized its microbiome.

Beyond documenting what microbes the skin acquires outdoors, repeated releases of a genetically uniform host allow a test of how skin communities assemble when exposure is restored. Whether skin communities will converge or diverge is not obvious: while shared exposure from a common outdoor species pool could drive convergence on a shared skin community as observed with human co-habitation, priority effects from the resident community or ecological drift could instead amplify divergence — among individuals, or among cohorts that arrive with different resident communities or experience different environmental conditions [24–29]. Distinguishing among these possibilities requires (a) multiple independent cohorts of the same genotype released into the same site, and (b) indoor controls held at outdoor-matched temperature and photoperiod, because warmth and humidity alter skin communities independently of additional microbial exposure [30].

Indoor controls are particularly important to capture within-vivarium variation: although experiments using lab animals assume reproducibility [31], uniformity is not always guaranteed. Gut bacterial communities and immune phenotypes of isogenic mice still diverge depending on vendor, shipment batch, and cage [32–37]. Given the skin’s sensitivity to its surroundings, the same likely holds for skin bacterial communities, although this has rarely been examined [16, 38, 39]. Fungal communities are even less characterized: laboratory mice are inconsistently colonized by fungi [20, 40, 41], likely because barrier housing with filtered air and sterilized bedding limits fungal exposure [42]. Thus, variation within the vivarium must be characterized alongside the effects of outdoor exposure.

We therefore released three independent cohorts of C57BL/6J mice from a single vendor into the same set of outdoor enclosures across two summers, with cagemates held indoors as controls under outdoor-matched climate and light conditions. We swabbed ear skin before release and four weeks later and sampled environmental substrates and oral cavities. We then profiled bacterial and fungal communities by 16S rRNA (V1-V3) and ITS1 amplicon sequencing, respectively. We used these data to address two questions: (1) How does rewilding change skin bacterial and fungal communities in composition, diversity, and newly acquired taxa? (2) Which features are consistent across independent cohorts, and are there cohort-specific features? We find that rewilding restructures both the bacterial and fungal communities of the skin. However, a cohort signature present at baseline persists outdoors, indicating that the laboratory mouse skin microbiome is dependent on both the environment and mouse colony history. These findings have important implications for understanding the ecology of skin symbionts as well as expanding the translational impact of the laboratory mouse in dermatology.

## MATERIALS AND METHODS

### Mice and Rewilding

Female 6-week-old C57BL/6J mice were purchased from Jackson Laboratory and housed in a specific pathogen-free facility at Princeton University (Princeton, NJ, USA) where light and temperature cycles were matched to the New Jersey summer for acclimation (Supplementary Methods S1). Three cohorts were studied: Cohort A (2024, n = 20), Cohort B (2025, n = 16), and Cohort C (2025, n = 16). All cohorts were housed in the same facility. Cohorts A and C arrived after the facility had switched to summer-matched conditions, whereas Cohort B arrived one week prior to the switch. After two weeks of acclimation to field temperatures and humidity, animals within cages were randomly assigned to two environmental groups: about half were released outdoors (hereafter, ‘Rewilded’; n = 27; Figure 1A), while the rest remained in the summer-matched lab conditions (hereafter, ‘Lab’; n = 25). The outdoor enclosures are described in Supplementary Methods S1 and in Leung et al., 2018 [19].

**Figure 1.**
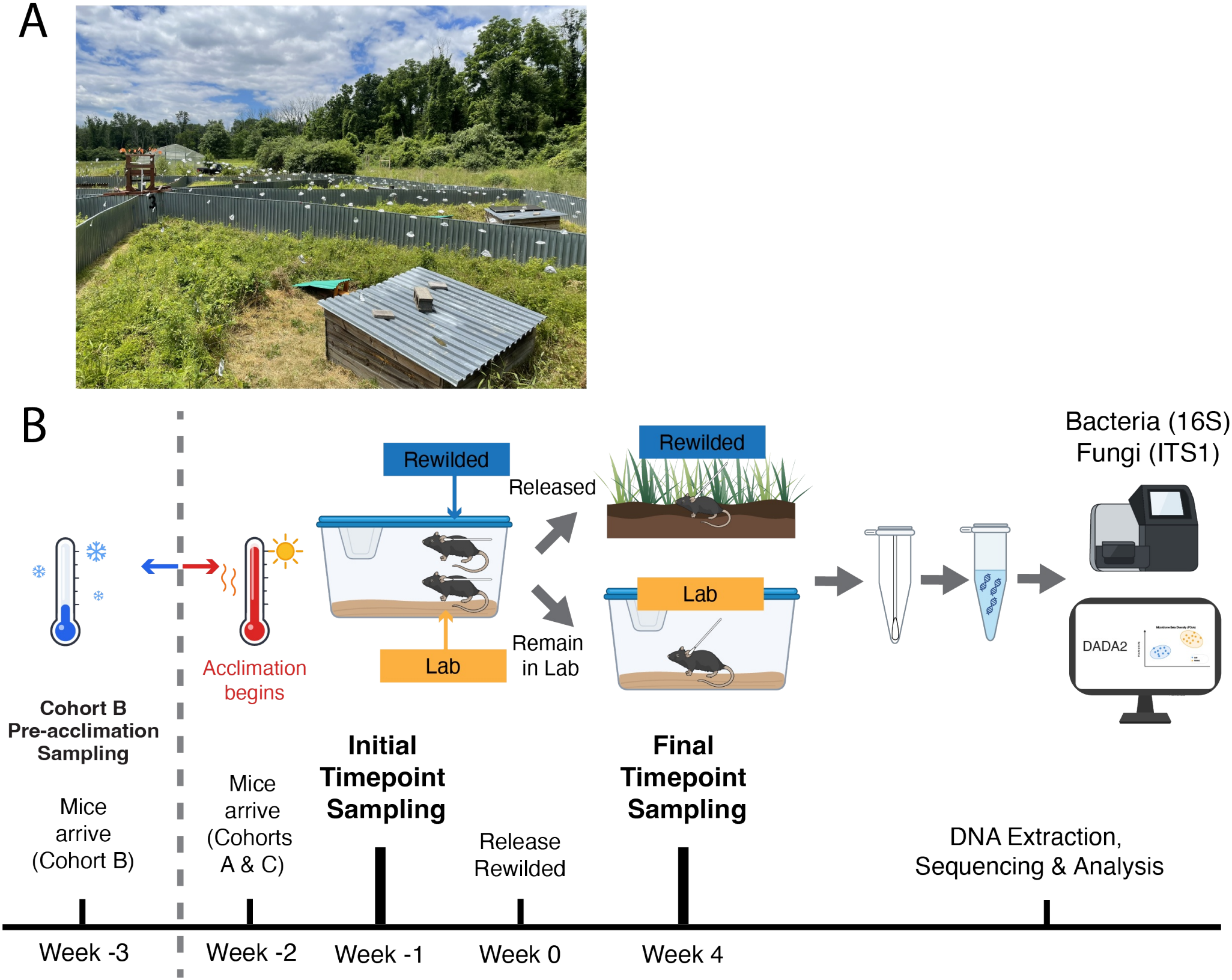
Study design. **(A)** Mice were released into outdoor enclosures located in Princeton, NJ U.S.A. **(B)** We studied three cohorts of female C57BL/6J mice from a single vendor (Cohort A, 2024, n = 20; Cohorts B and C, 2025, n = 16 each). Within each cage, mice were randomly assigned to remain in the vivarium (Lab) or to be released into the outdoor enclosures (Rewilded), so that most cages contributed mice to both groups. Cohort B was initially received in a standard vivarium while Cohorts A and C were received into the acclimated vivarium whose light and temperature cycles were matched to the New Jersey summer. Hence, we swabbed Cohort B mice before acclimation began (Figure S1A, S2D, S5A, and S6D). We then swabbed all mice before release (Initial, Week -1) and four weeks after release (Final, Week 4). Swab DNA was profiled by 16S rRNA V1–V3 (bacteria) and ITS1 amplicon (fungi) sequencing and processed with DADA2.

### Sample collection and sequencing

We used Puritan Sterile Foam Tipped Applicators (REF# 25-1506 1PF) to swab the ear skin of the mice. Each swab was pre-moistened with pre-aliquoted Yeast Cell Lysis Buffer (MasterPure MPY80200) and rubbed firmly back and forth over the right ear pinnae for 20 seconds. Cohort B was additionally sampled on arrival, before acclimation started (hereafter, ‘Pre-acclimation’). For all mice, we sampled baseline skin communities in the lab before release (hereafter, ‘Initial’). We again sampled both Rewilded and Lab groups four weeks post-release (hereafter, ‘Final’). To identify putative environmental sources, we also analyzed soil collected inside and outside the enclosures in 2021 and two plant leaves (poison ivy and a legume) collected in July 2024 (Supplementary Methods S11). Swabs were rubbed firmly for 20 seconds for both soil and plant leaves. In addition, oral swabs were collected in 2025 from Rewilded mice that were not part of the skin cohorts, using Puritan Sterile Polyester Tipped Applicators (REF# 25-800 1PD 50). The oral cavity (cheek and tongue) was thoroughly swabbed for 30 seconds.

We processed the skin swabs, extraction blanks, environmental samples (soil and plant leaves), oral swabs and mock communities as described in Park et al., 2022 [43] (Supplementary Methods S2). We amplified the 16S rRNA V1-V3 region (27F/534R) and the fungal ITS1 region and sequenced them on an Illumina MiSeq at the NIH Intramural Sequencing Center.

### Sequence processing, taxonomic assignments and filtering

We used the DADA2 pipeline to infer amplicon sequence variants (ASVs) [44] (Supplementary Methods S3). We then assigned taxonomy with the DADA2 naïve Bayesian classifier (assignTaxonomy), using the Greengenes2 database (release 2024.09) [45] for bacteria and UNITE (version 10.0, release 19.02.2025) [46] for fungi. For ASVs left unclassified at genus or species, we used BLASTN (megablast) [47] against the NCBI databases (Supplementary Methods S4).

Sample metadata (Table S1), taxonomy, and ASV tables were assembled into phyloseq objects [48]. We removed off-target, chloroplast and mitochondrial, rare, and contaminant (decontam) [49] ASVs, then excluded libraries with fewer than 1,000 reads (Supplementary Methods S5). We obtained 1,251,679 16S V1-V3 bacterial and 776,313 ITS1 fungal reads (Table S2C). Of the 52 mice, 51 (20, 15, and 16 in Cohorts A, B, and C, respectively) yielded at least one usable skin library; 93 of 119 16S and 77 of 119 ITS1 skin libraries were retained, including 7 and 12 from Pre-acclimation (Table S2C; Initial and Final numbers per group in Tables S3A and S7A). Some excluded libraries had few reads after DADA2 processing, whereas others (15 of 26 for 16S; 32 of 42 for ITS1) had ≥1,000 reads but fell below this threshold once off-target sequences were removed, mainly plant sequences likely from chow (chloroplast 16S and cereal 18S rRNA).

Because library size remained associated with composition after filtering, log_10_ read depth was included as a covariate in the phylum-level, PERMANOVA, and alpha diversity models [50]. We did not rarefy sequencing counts: samples from Lab mice had substantially lower read depths, so rarefying to the minimum library size would have discarded many high-quality reads from the Rewilded group. Genus-level analyses used counts agglomerated with tax_glom (Narm = FALSE).

### Composition and phylum level comparisons

We summarized the phylum- and genus-level relative abundances per mouse: phylum captures the broad compositional shifts, and genus is the finest rank assigned for most of the reads (on average, 90.4% of bacterial and 96.7% of fungal reads per library, compared with 62.4% and 74.1% at the species level). The relative abundance of each major phylum was modeled by beta regression (glmmTMB, logit link; Supplementary Methods S6) with group, timepoint, their interaction, cohort, and mean-centered log_10_ read depth as fixed effects, and mouse and cage as random intercepts. Cohort-adjusted marginal means and Initial-to-Final contrasts within each group were obtained with emmeans, with Benjamini-Hochberg adjustment across phyla within group, and the group × timepoint interaction was tested as the ratio of the groups’ odds ratios (Tables S4, S8).

### Differential abundance at the genus level

We used ALDEx2 [51] to quantify genus-level differences between Rewilded and Lab mice at the Final timepoint. Specifically, we applied generalized linear models on centered log-ratio-transformed counts, with group and cohort as predictors; p-values were averaged over Monte-Carlo instances and Holm-adjusted, and genera with adjusted p < 0.05 are reported with the model coefficient (log2 scale) as effect size (Supplementary Methods S7). We used the same procedure to compare cohorts at the Initial timepoint and among Rewilded mice at the Final timepoint (Figures S1 and S5).

### Community composition

We assessed community composition using Aitchison distance (Supplementary Methods S8). We used Principal Component Analysis (PCA) to visualize compositional differences across environmental groups and timepoints. We then performed permutational multivariate analysis of variance (PERMANOVA) [52] separately at each timepoint, to ensure that each mouse contributed a single sample. We ran two models with read depth, cohort, and environmental group as variables: one as an additive model and the second as a cohort × environmental group interaction model. We then compared multivariate dispersion between Rewilded and Lab mice at the Final timepoint (betadisper) [53]. Each mouse’s distance to its group centroid was computed twice, once against a centroid per environmental group and once against cohort-specific centroids.

### Alpha diversity

We calculated Shannon, Gini-Simpson and observed-ASV indices per sample (Supplementary Methods S9). Each index was modeled with a linear mixed model using lme4, including group, timepoint, their interaction, cohort, and log_10_ read depth as fixed effects and mouse and cage as random intercepts, with Kenward-Roger degrees of freedom [50, 54]. Four planned contrasts (Final – Initial within each group; Rewilded – Lab at each timepoint) were Benjamini-Hochberg-adjusted within index. For Cohort B, Pre-acclimation, Initial, and Final (Lab mice only) samples were compared in a separate model.

### Rewilded-exclusive ASVs

We called an ASV Rewilded-exclusive if it was present in at least two Rewilded mice of every cohort and absent from all Initial samples and from all Lab samples at the Final timepoint (Supplementary Methods S10). We considered an ASV to be present in a sample when it had ≥10 reads and ≥0.01% of that sample’s reads. Per-cohort Rewilded-exclusive sets were defined separately within each cohort as ASVs present in ≥50% of that cohort’s Rewilded mice and absent from all of that cohort’s Initial samples and Final Lab samples.

All analyses were run in R; package versions are listed in Supplementary Methods S12.

## RESULTS

### Rewilding reshapes the skin bacterial community of laboratory mice

We studied the bacterial and fungal microbiome on the skin of three mouse cohorts across environmental groups (Rewilded and Lab) and timepoints (Initial and Final; Figure 1B). We first characterized the relative abundance of major taxa on the skin of Rewilded and Lab mice (Figure 2A). At the Initial timepoint, when all the mice were still in the lab, Bacillota and Bacteroidota were the dominant phyla, together accounting for on average ∼96% of reads (Figure 2A, top panels; Table S3A). Genus-level composition varied by cohort. For instance, *Staphylococcus* and *Mammaliicoccus* were more prominent in Cohort A (30.8% and 12.0% mean relative abundances) than in Cohorts B and C (*Staphylococcus* 2.9% and 1.2%; *Mammaliicoccus* 0.9% and <0.1%, respectively), whereas *Duncaniella* dominated in Cohort B and *Lepagella* in Cohort C (Table S3A). Cage also affected composition; for example, in Cohort A, Bacillota abundance differed across four cages (58.4 – 94.2% cage means; from per-mouse values in Table S3B). We therefore included cage as a random effect in our downstream analysis. In Cohort B, the only cohort sampled before acclimation, we observed similar patterns at Pre-acclimation, where Bacillota and Bacteroidota were dominant, with high individual heterogeneity at the genus level (Figure S1A).

**Figure 2.**
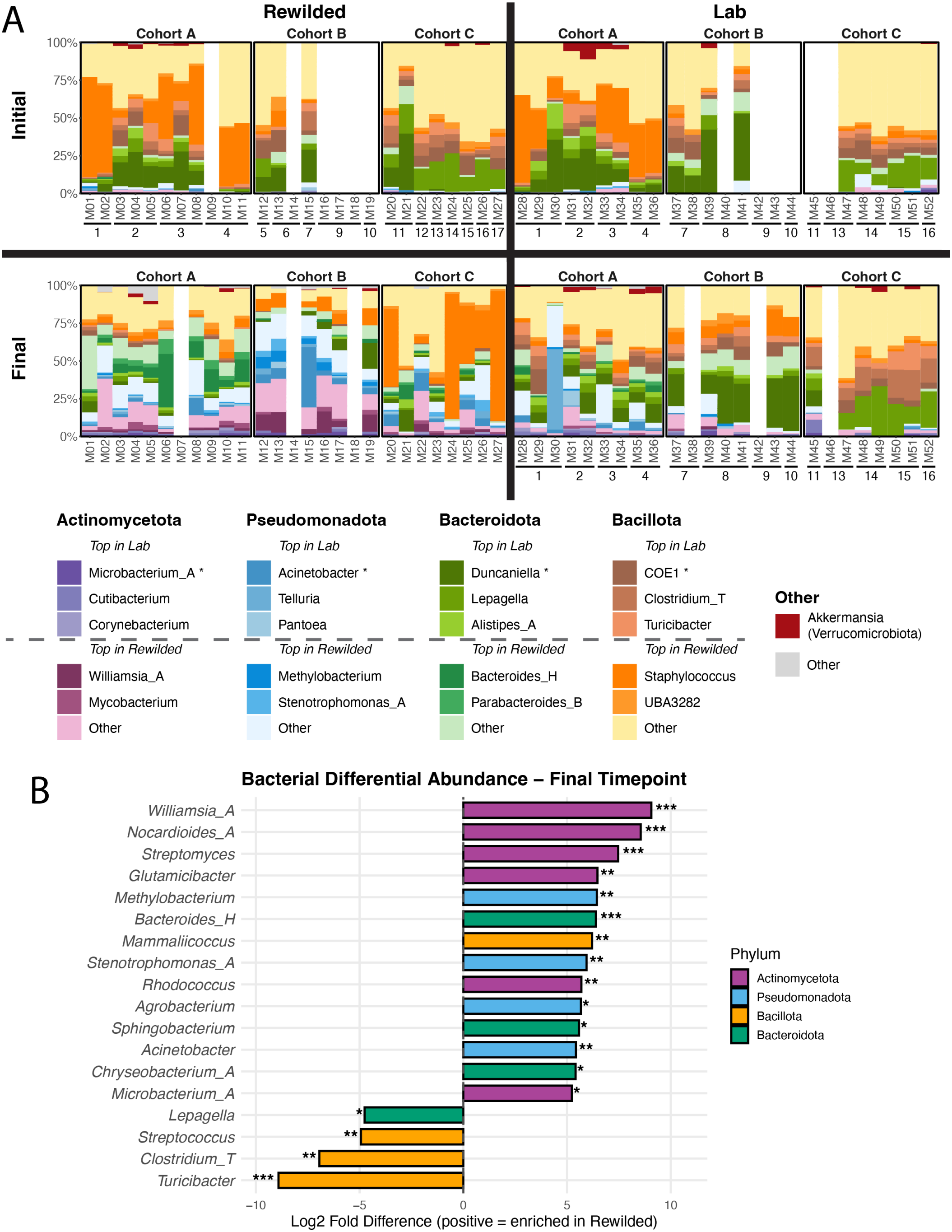
Rewilded and Lab mice have distinct bacterial compositions. **(A)** Relative abundance of skin bacteria in each mouse at the Initial (top) and Final (bottom) timepoints, by environmental group and cohort. The four most abundant phyla (Actinomycetota, Pseudomonadota, Bacteroidota, Bacillota) are shown as color families. Within each phylum, the three most abundant genera at the Final timepoint in Lab and in Rewilded mice are shown individually; the remaining genera, together with reads unassigned at genus level, are pooled as that phylum’s “Other”. Asterisks mark genera among the top three in both groups. Among the remaining phyla, *Akkermansia* (Verrucomicrobiota) is shown in red, and all others are pooled in gray. Mouse IDs are given below each bar, with lines and numbers beneath them indicating the cages the mice were housed in while in the vivarium. **(B)** Genera differentially abundant between Rewilded and Lab mice at the Final timepoint (ALDEx2 generalized linear model on genus-agglomerated, centered log-ratio-transformed counts, with group and cohort as predictors). Bars show the group coefficient (log_2_ scale); positive values indicate higher abundance in Rewilded mice. Bar color denotes phylum. Holm-adjusted p: * < 0.05, ** < 0.01, *** < 0.001.

Rewilding drove pronounced shifts in the relative abundance of skin bacterial taxa (Figure 2A, bottom left panels). At the phylum level, Actinomycetota and Pseudomonadota increased 10.8- and 4.8-fold between the Initial and Final timepoints in Rewilded mice (Table S4A): these gains were the most consistent feature of rewilding across all cohorts (Table S4B). At the genus level, we saw acquisition of a shared set of taxa that were absent or at low abundance at the Initial timepoint and in Lab mice at the Final timepoint. For instance, *Nocardioides_A* was detected in just 1 of 22 Lab mice at the Final timepoint but colonized 23 of 24 Rewilded mice across all cohorts (Table S3B). Acquisition of other taxa was cohort dependent: e.g., *Williamsia_A* reached a mean relative abundance of 10.4% in Cohort B Rewilded mice but remained low in Cohorts A and C (Table S3A). Lab mice showed smaller shifts: abundances of Actinomycetota and Pseudomonadota were low relative to Rewilded mice (4.1% and 7.6%, respectively; Table S4A). At the genus level, *Cutibacterium* increased in all three cohorts of Lab mice, whereas *Telluria* was confined to Cohort A, where it reached ∼54% in one individual (Tables S3A and S3B).

Because some genera increased within Rewilded mice relative to Lab mice that stayed in the vivarium, we formally quantified which genera were differentially abundant on the skin of Rewilded vs Lab mice at the Final timepoint. ALDEx2 (ANOVA-Like Differential Expression) analysis, with cohort as a covariate, identified 14 genera that were enriched in Rewilded mice (Figure 2B). Ten of these were members of Actinomycetota and Pseudomonadota, consistent with our observations at the phylum level. In contrast, four genera enriched in Lab mice (*Turicibacter, Clostridium_T, Streptococcus*, and *Lepagella*) were exclusively Bacillota and Bacteroidota. Genera also differed between cohorts, both in all mice at the Initial timepoint (Figure S1B) and among Rewilded mice at the Final timepoint (Figure S1C). In all, laboratory mice gained distinct taxa once released outdoors, although the genera acquired varied somewhat across cohorts.

### Rewilding drives significant compositional divergence and increases alpha diversity in skin bacteria

We next used ASV-level data to quantify how much the bacterial communities changed, what accounted for the change, and how variable it was between individuals. In a PCA on Aitchison distances, the Final samples from Rewilded and Lab mice separated clearly, with individual trajectories showing directional shifts upon rewilding (Figure 3A). Between the Initial and Final timepoints, the communities of Rewilded mice moved 2.2-fold further in Aitchison distance than those of Lab mice (20.45 vs 9.22, p < 0.0001; Table S5A).

**Figure 3.**
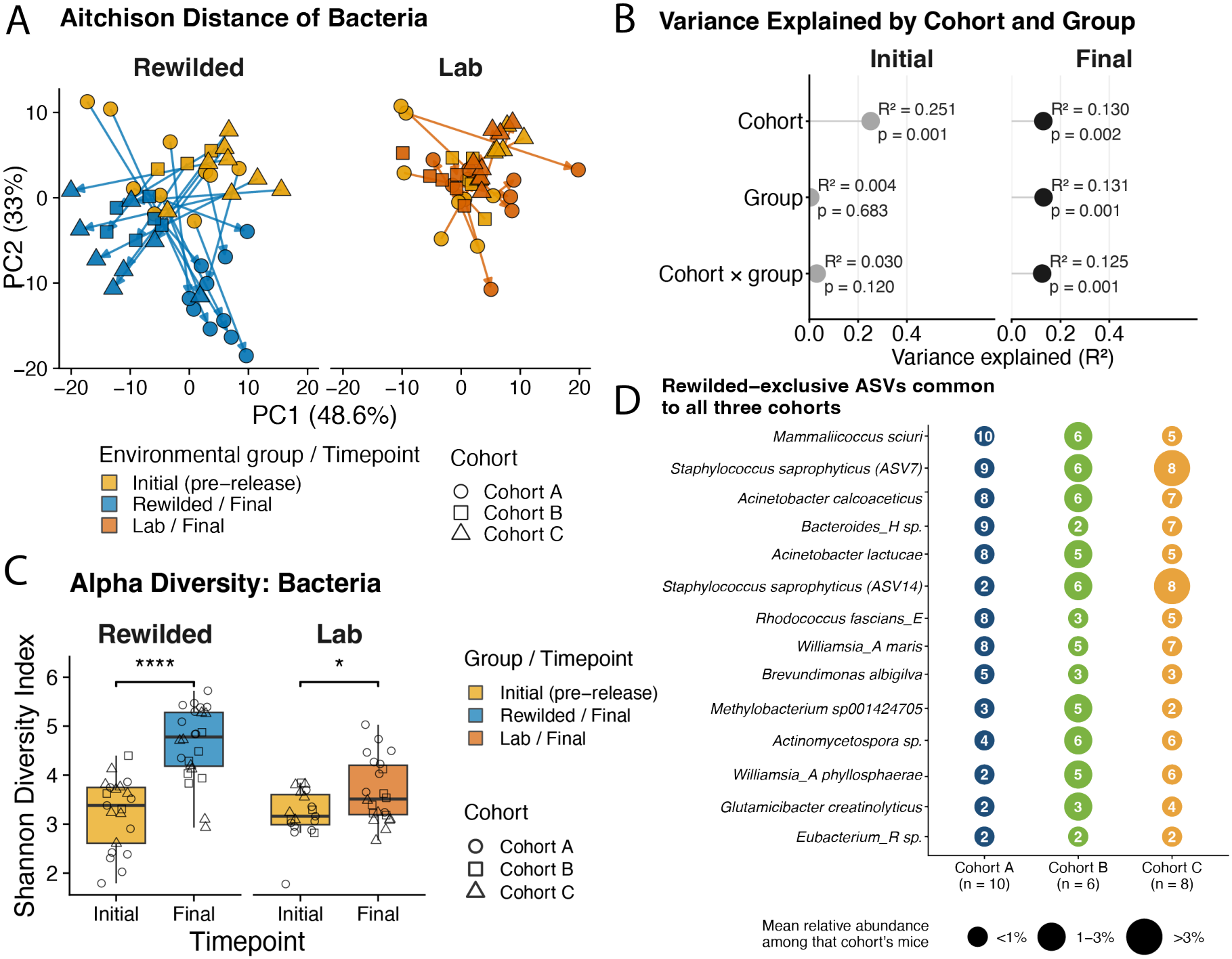
Rewilding shifts bacterial composition and diversity in a cohort-dependent manner and adds a shared set of Rewilded-exclusive ASVs. **(A)** Principal component analysis of Aitchison distances (robust centered log-ratio transform of ASVs present in ≥5% of samples). Arrows connect the Initial and Final samples of each mouse (if both exist); shape denotes cohort and color the environmental group × timepoint. **(B)** Variation explained (R²) by cohort, environmental group and their interaction in bacterial PERMANOVA run separately at each timepoint (adonis2, marginal tests, 999 permutations, log_10_ read depth as covariate; p-values for terms from permutations restricted within cage). Cohort and environmental group R² are from the additive model; the interaction R² from a separate model containing the interaction. **(C)** Bacterial Shannon diversity by environmental group and timepoint. Points are samples (shape = cohort); boxes show the median and interquartile range. Brackets give Initial-to-Final contrasts of cohort-adjusted estimated marginal means from a linear mixed model with environmental group, timepoint, their interaction, cohort and log_10_ read depth as fixed effects and cage and mouse as random intercepts (Kenward–Roger df; Benjamini–Hochberg adjustment across the four planned contrasts; * p < 0.05, **** p < 0.0001; Table S6A). **(D)** Rewilded-exclusive bacterial ASVs (≥10 reads and ≥0.01% of the sample, in at least two Rewilded mice of every cohort and absent from all Initial samples and from all Lab samples at the Final timepoint). Numbers give the mice of each cohort carrying the ASV (n = Rewilded mice with a Final library); circle size gives the ASV’s mean relative abundance among that cohort’s Rewilded mice at the Final timepoint. Labels give the finest taxonomic assignment; two ASVs assigned to *Staphylococcus saprophyticus* are shown separately.

We performed PERMANOVA to disentangle the contributions of environmental group and cohort. At the Initial timepoint, cohort was the only significant term (R² = 0.251, p = 0.001; Figure 3B and Table S5B). In contrast, at the Final timepoint, both environmental group and cohort significantly contributed (R² = 0.131 and 0.130; p = 0.001 and 0.002, respectively; Figure 3B and Table S5B). Their interaction also had a large effect (R² = 0.125, F = 7.27, p = 0.001; Figure 3B and Table S5B), showing that the effect of rewilding varied by cohort.

We also asked whether rewilding made bacterial composition more variable among mice, by comparing multivariate dispersion between Rewilded and Lab mice at the Final timepoint (betadisper). Overall, Rewilded mice were marginally more dispersed than Lab mice (cohort-adjusted mean distance to centroid 10.58 vs 7.20, p = 0.060; Table S5C). However, within-cohort spreads were indistinguishable between Rewilded and Lab mice (6.03 vs 5.86, p = 0.892; Table S5C). Rewilding therefore moved each cohort’s skin microbial community in its own direction without making mice within a cohort more variable than Lab mice.

We next asked whether the Rewilded skin bacterial communities were more diverse than those of Lab mice (Shannon diversity; Figure 3C). Rewilded mice showed a significant increase in cohort-adjusted Shannon diversity from Initial to Final timepoints (3.30 to 4.46, p < 0.0001), while Lab mice demonstrated a modest increase (3.30 to 3.80, p = 0.018; Table S6A). The groups did not differ at the Initial timepoint (3.30 vs 3.30, p = 0.989; Table S6A). At the Final timepoint, Rewilded mice had higher Shannon diversity than Lab mice (4.46 vs 3.80, p = 0.005; environmental group × timepoint interaction p = 0.025; Table S6A). Other alpha diversity indices showed similar results (Figures S2A and S2B; Table S6A). However, these changes in diversity differed by cohort: Rewilded mice in Cohorts B and C showed smaller, non-significant increases (p = 0.246 and 0.193, respectively; Table S6B; Figure S2C). Shannon diversity also rose within the lab between the Pre-acclimation and Initial timepoints in Cohort B (p < 0.0001; Figure S2D).

To identify bacterial taxa that predictably colonized Rewilded mice, we examined the ASVs found only on Rewilded mice across all cohorts (hereafter, “Rewilded-exclusive”). There were 14 Rewilded-exclusive bacterial ASVs (Figure 3D; Table S11), many of which belong to the genera differentially abundant in Rewilded mice (*Acinetobacter, Bacteroides_H, Glutamicibacter, Mammaliicoccus, Methylobacterium, Rhodococcus,* and *Williamsia_A*; Figure 2B). Three of the Rewilded-exclusive ASVs were also present in the oral cavity (*Bacteroides_H* sp*., Mammaliicoccus sciuri,* and *Staphylococcus saprophyticus*; Figure S3A). Although none of the Rewilded-exclusive ASVs were present in the soil, we found four ASVs classified as *Nocardioides_A baekrokdamisoli* that were shared between soil and Rewilded mice but absent from all Lab mice; one of the four occurred in all three cohorts (Figure S3B).

Although Rewilded-exclusive ASVs were present in all three cohorts, their mean relative abundance was only 2.1% in Cohort A, whereas Cohorts B and C had 17.8% and 15.5%, respectively (Figure S4A). The same pattern held when we defined Rewilded-exclusive ASVs within each cohort (Figure S4B). Thus, despite shared signals, the colonization pattern varied across cohorts.

### Rewilding increases skin fungal colonization of laboratory mice

We also characterized skin fungal communities by ITS1 amplicon sequencing. At the Initial timepoint, only 25 of 52 samples yielded an ITS1 library (Table S2C). Of the 27 excluded Initial libraries, 22 consisted mostly of plant reads, which likely indicates low fungal loads on laboratory mice (Figure 4A). The 25 retained Initial samples were largely dominated by Ascomycota, with *Saccharomyces*, *Alternaria,* and *Fusarium* among the abundant genera (Table S7A). The same genera were abundant in Cohort B at Pre-acclimation (Figure S5A).

**Figure 4.**
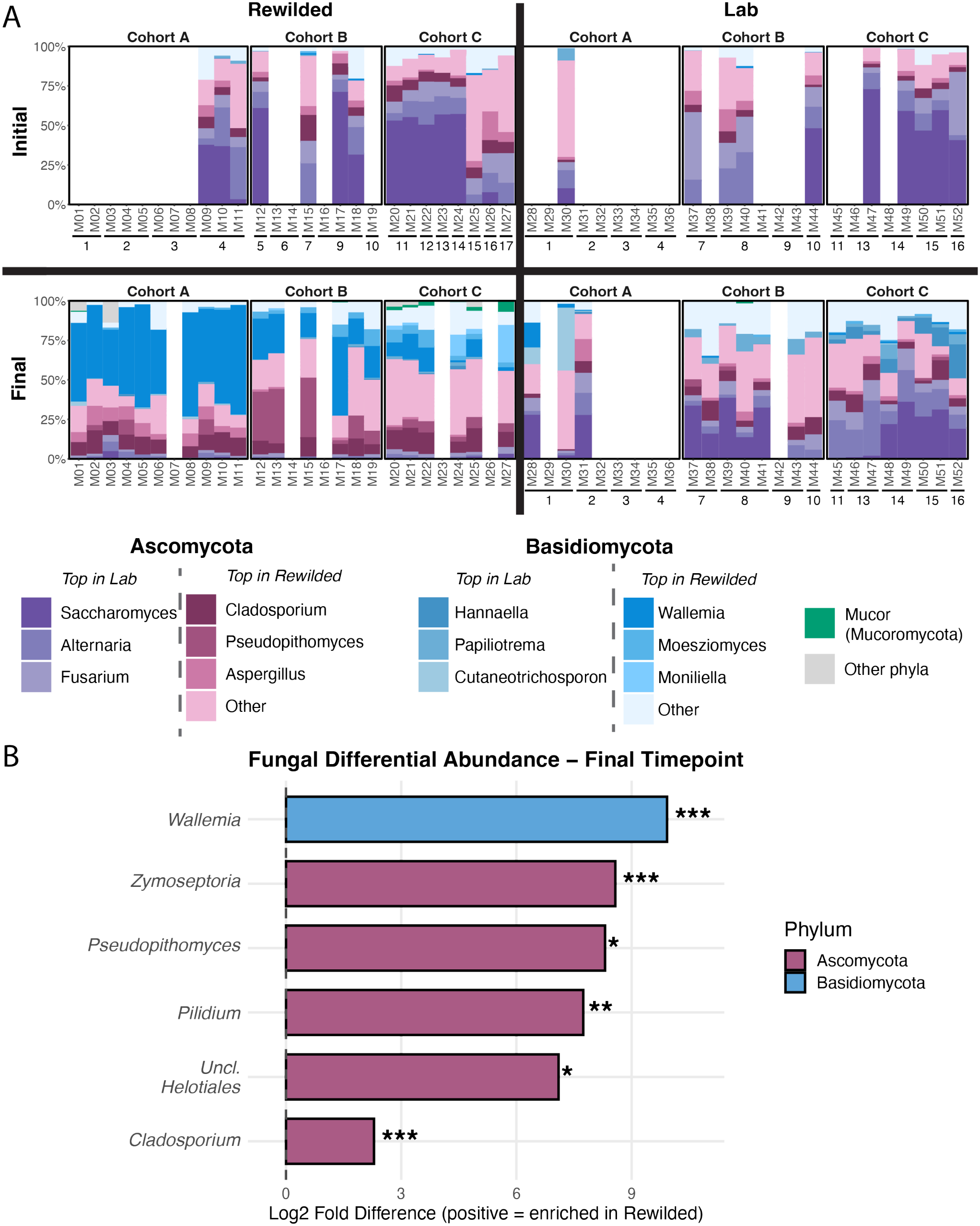
Rewilding increases fungal colonization of laboratory-mouse skin. **(A)** Relative abundance of skin fungi in each mouse at the Initial (top) and Final (bottom) timepoints, by group and cohort. The two most abundant phyla (Ascomycota, Basidiomycota) are shown as color families. Within each phylum, the three most abundant genera at the Final timepoint in Lab and in Rewilded mice are shown individually; the remaining genera, together with reads unassigned at genus level, are pooled as that phylum’s “Other”. Asterisks mark genera among the top three in both groups. Among the remaining phyla, *Mucor* (Mucoromycota) is shown in green, and all others are pooled in gray. Mouse IDs are given below each bar, with lines and numbers beneath them indicating the cages the mice were housed in while in the vivarium. Empty slots are mice without an ITS1 library at that timepoint. **(B)** Fungal genera differentially abundant between Rewilded and Lab mice at the Final timepoint (ALDEx2 generalized linear model on genus-agglomerated, centered log-ratio-transformed counts, with group and cohort as predictors; one feature is an ASV unresolved below order Helotiales, ASV57). Bars show the group coefficient (log_2_ scale); positive values indicate higher abundance in Rewilded mice; color denotes phylum. Holm-adjusted p: * < 0.05, ** < 0.01, *** < 0.001. No genus was enriched in Lab mice.

Fungal communities had shifted in both Rewilded and Lab groups at the Final timepoint: Ascomycota decreased while Basidiomycota increased (Table S8A). As for bacteria, we observed cohort dependence: among Rewilded mice, Basidiomycota was most abundant in Cohort A (60.2%), largely driven by the genus *Wallemia* (54.4%), while Cohorts B and C had less Basidiomycota (41.2% and 36.4%) and less *Wallemia* (26.4% and 10.0%; Table S7A). The Basidiomycota increase on Lab mice was driven by different genera across cohorts (*Cutaneotrichosporon, Papiliotrema*, *Hannaella*, and *Rhodotorula*; Table S7A).

We next quantified which genera were enriched in Rewilded vs Lab mice at the Final timepoint using ALDEx2 (Figure 4B): *Wallemia* showed the largest increase, followed by *Zymoseptoria*, *Pseudopithomyces*, *Pilidium*, and *Cladosporium*, along with an unresolved ASV in the order Helotiales (ASV57). In contrast to bacteria, no taxa were significantly enriched in Lab mice at the Final timepoint. Among Rewilded mice, *Wallemia* was more abundant in Cohort A than in Cohort C (Figure S5B). Together with the low fungal loads in Lab mice, this indicates that rewilding primarily added to, rather than displaced, the skin mycobiome, with gains that varied by cohort.

### Rewilding induces distinct fungal compositional shifts and unique taxa acquisition across cohorts

We next compared fungal composition at the ASV level. Rewilded and Lab fungal communities separated clearly on the PCA plot (Figure 5A). As with bacteria, fungal communities of Rewilded mice shifted further between Initial and Final timepoints than those of Lab mice (median Aitchison distance 12.62 vs 4.58; cohort-stratified van Elteren test, p = 0.00139; Table S9A). In PERMANOVA, neither environmental group nor cohort explained significant variance at the Initial timepoint, whereas at the Final timepoint, environmental group and cohort explained 13% and 20% of the variation, respectively (both p = 0.001; Figure 5B; Table S9B). Their interaction was also significant but explained less variation (R² = 0.10, p = 0.001; Figure 5B; Table S9B). Hence, rewilding altered fungal compositions, although underlying cohort differences remain.

**Figure 5.**
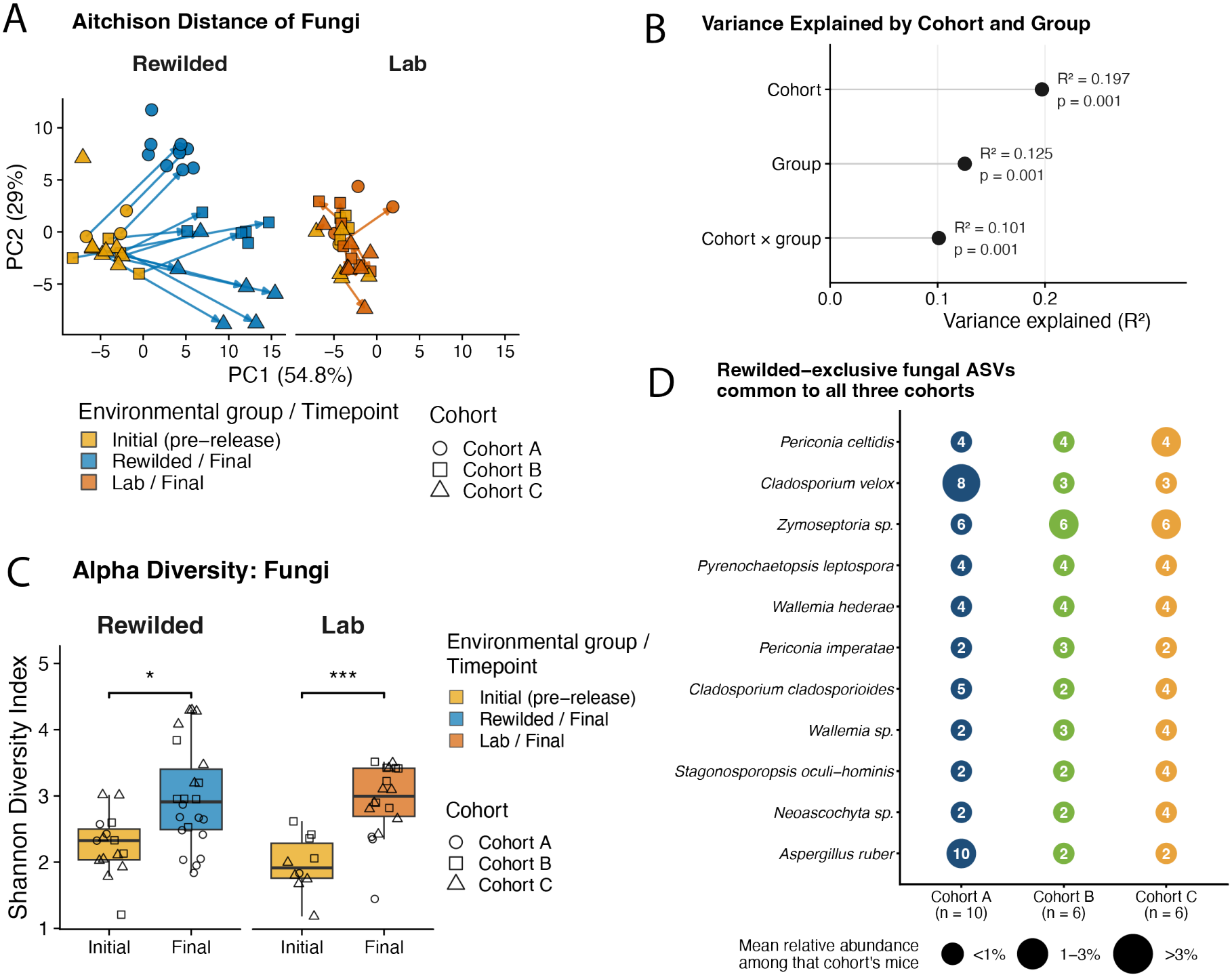
Rewilding shifts fungal composition in a cohort-dependent manner and adds Rewilded-exclusive fungal ASVs. **(A)** Principal component analysis of fungal Aitchison distances (robust centered log-ratio transform of ASVs present in ≥5% of samples). Arrows connect the Initial and Final samples of each mouse (if both exist); shape denotes cohort and color the environmental group × timepoint. **(B)** Variation explained (R²) by cohort, environmental group and their interaction in fungal PERMANOVA at the Final timepoint (adonis2, marginal tests, 999 permutations, log_10_ read depth as covariate; p-values for terms from permutations restricted within cage). Cohort and environmental group R² are from the additive model; the interaction R² from a separate model containing the interaction. **(C)** Fungal Shannon diversity by environmental group and timepoint. Points are samples (shape = cohort); boxes show the median and interquartile range. Brackets give Initial-to-Final contrasts of cohort-adjusted estimated marginal means from a linear mixed model with environmental group, timepoint, their interaction, cohort and log_10_ read depth as fixed effects and cage and mouse as random intercepts (Kenward–Roger df; Benjamini–Hochberg adjustment across the four planned contrasts; * p < 0.05, *** p < 0.001; Table S10A). **(D)** Rewilded-exclusive fungal ASVs (≥10 reads and ≥0.01% of the sample, in at least two Rewilded mice of every cohort and absent from all Initial samples and from all Lab samples at the Final timepoint). Numbers give the mice of each cohort carrying the ASV (n = Rewilded mice with a Final library); circle size gives the ASV’s mean relative abundance among that cohort’s Rewilded mice at the Final timepoint. Labels give the finest taxonomic assignment.

We also compared dispersion at the Final timepoint, excluding Cohort A due to small sample size. Overall, Rewilded mice were more dispersed than Lab mice (5.79 vs 3.91, p = 0.00431; Table S9C). However, there were no differences in cohort-specific dispersions (Rewilded vs Lab 4.47 vs 3.82, p = 0.231; Table S9C). Thus, as with bacteria, Rewilded cohorts differed more from one another than Lab cohorts did, but variability within each cohort was similar.

We next measured how fungal alpha diversity varied across treatments, cohorts, and time, using the Shannon diversity index. Diversity increased in both Rewilded and Lab mice between Initial and Final timepoints (Figure 5C; Table S10A). With the Gini-Simpson and observed-ASV indices, however, the increase in Rewilded mice was not significant (Figures S6A and S6B; Table S10A). Shannon diversity also differed among cohorts outdoors: Rewilded Cohorts B and C were higher than Cohort A (Figure S6C; Table S10D). This difference was associated with the dominance of the genus *Wallemia*, whose relative abundance was strongly negatively correlated with Shannon diversity across Rewilded mice (r = -0.83, p < 0.0001; Table S10E). In Cohort B, fungal diversity did not change during acclimation (Figure S6D).

We then identified 11 Rewilded-exclusive fungal ASVs shared across all three cohorts (Figure 5D; Table S11). Some of these ASVs belonged to genera enriched in Rewilded mice (*Wallemia, Zymoseptoria* and *Cladosporium*; Figure 4B). Other ASVs included members of *Periconia, Pyrenochaetopsis, Stagonosporopsis, Neoascochyta,* and *Aspergillus.* Two Rewilded-exclusive ASVs (*Wallemia* sp. and *Pyrenochaetopsis leptospora*) were also present in oral cavities (Figure S7A), while *Cladosporium cladosporioides*, *Periconia imperatae*, *Zymoseptoria* sp. and *Neoascochyta* sp. were present on plant leaves (Figure S7B).

Mean relative abundance of Rewilded-exclusive ASVs differed by cohort: 7.9% of reads in Cohort A, vs 3.2% and 4.7% in Cohorts B and C (Figure S8A). We also analyzed Rewilded-exclusive ASVs separately by cohort (Figure S8B). Cohort C had more Rewilded-exclusive ASVs than Cohort B (92 vs 36), and they were more abundant (42.6% vs 14.7% on average). Hence, although taxa such as *Wallemia* colonized the skin of all Rewilded mice, the fungi acquired outdoors otherwise differed markedly among cohorts.

## DISCUSSION

The effect of cumulative environmental exposures on holobiont composition and mammalian health is increasingly appreciated [15, 55]. We thus provided semi-natural environmental exposures to inbred laboratory mice – a process we have previously described as “rewilding” [15, 18–23] – and asked how it changes the bacterial and fungal communities on the skin and which features are consistently observed across cohorts. For bacteria, the most consistent change was a gain of Actinomycetota and Pseudomonadota, dominant phyla in soil and plant-surface communities [56–58], mirroring the shift observed when human skin contacts soil and vegetation [8–10]. The burrowing, seed foraging, and shared use of feeding stations that Rewilded mice exhibit provide plausible routes of this exposure [15, 18, 19, 21]. The majority of the genera enriched in Rewilded mice are common environmental aerobes [56, 57], and many Rewilded-enriched genera and Rewilded-exclusive ASVs have been previously identified in soil or plants (Table S11). The absence of Rewilded-exclusive ASVs from our soil samples is likely because the soil was collected years before our experiments.

Fungi on the skin of Rewilded mice were also distinct from those of Lab mice. Whereas over half of the mice yielded no usable fungal library before release, 22 of 26 Rewilded mice yielded one after four weeks outdoors (Figure 4A; Table S7A). All 22 of these mice were colonized by *Wallemia* spp. (Table S7B). We posit that this is due to the xerotolerance of *Wallemia*, which occurs in diverse environments including soil, indoor and outdoor air, agricultural aerosols, and dried or salted foods [59, 60]. Given that the skin is generally described as dry [1], it may be an ideal habitat for *Wallemia*. Besides *Wallemia,* other Rewilded-enriched fungal genera were also previously isolated from soil or plants (Table S11). Consistent with environmental acquisition, several fungal ASVs found only on Rewilded skin were detected on plant leaves from the enclosure (Figure S7B). Although our limited environmental sampling likely underestimates this overlap, our data suggest that Rewilded mice acquire environmentally derived bacteria and fungi on the skin within just a few weeks outdoors.

We note, however, that gut-associated microbial signatures were also observed on the skin of Rewilded mice: *Bacteroides_H* was enriched in Rewilded mice (Figures 2B and 3D), and this genus has also been shown to increase in the gut of Rewilded mice [20]. Moreover, some of the Rewilded-exclusive bacterial and fungal ASVs were present in the oral cavity (Figures S3A and S7A). Such gut-skin and oral-skin overlap is unlikely to be unique to Rewilded mice because mice engage in coprophagy and grooming, depositing and re-acquiring gut or oral microbes within their living environment [61, 62]. Thus, the skin microbiota of mice outdoors appears to represent not only environmentally acquired taxa but also taxa shared across body sites.

The changes we observed outdoors were only partly reproducible across cohorts. Despite the shared gains described above, a cohort signature persisted outdoors: many Rewilded-exclusive bacterial and fungal ASVs were specific to a single cohort (Figures S4B and S8B), and the cohort × environmental-group interaction explained about as much bacterial variation as each factor alone (Figure 3B; Table S5B). One possible reason is the priority effect, where pre-existing organisms change resources or environmental conditions for species that colonize later [27, 28, 63–65]. The cohorts already differed in their bacterial taxa at the Initial timepoint (Figure S1B). This is consistent with each shipment of mice arriving from the vendor with a distinct community, as shown previously for the gut microbiota [32, 34, 66]. Hence, each cohort was released outdoors with different starting communities on the skin, which may have constrained which taxa establish later [33, 35, 37].

Another likely reason is that each cohort experienced different local conditions. Specifically, temperature affects skin bacteria: in humans, a high-temperature, high-humidity environment favors bacterial growth relative to a moderate-temperature, low-humidity environment [30]. Our data from Cohort B also support this: bacterial diversity rose while the mice were acclimated to summer conditions indoors, before any outdoor exposure (Figure S2D). Although we cannot rule out an effect of time since arrival at the facility, this suggests that climate may shape skin bacterial communities even without new environmental sources and could therefore contribute to differences among cohorts.

Previous studies of the mouse skin microbiome reported that a significant fraction of microbial variance remains unexplained even after accounting for cage, age, and sex [16, 38], and our Lab mice showed the same pattern: some bacterial genera varied by cage, but co-housed individuals still differed in the taxa they harbored (Figure 2A and Table S3B). Co-housed mice share a dispersal pool, so heterogeneity within a cage implies drift or host filtering acting on top of shared dispersal, as observed in other systems [67, 68]. Drift, the random variation in colonization and loss, is expected to be strong in low-biomass communities such as skin [24, 69], whereas host filtering reflects individual differences in skin physiology and immunity [3, 70].

Our results also shed light on earlier comparisons of skin bacteria between laboratory mice and mice with wild microbiota. Notably, Belheouane et al. (2020) reported that the skin of wild mice is dominated by diverse *Staphylococcus* spp. most closely matching novobiocin-resistant species [16]. They reported that wild and C57BL/6J mice both carried *S. xylosus*/*S. saprophyticus* but as distinct ASVs. Consistent with this, two ASVs assigned to *S. saprophyticus* were found only in our Rewilded mice (Figure 3D), suggesting that they were acquired outdoors. However, their C57BL/6J mice already carried Actinomycetota and Pseudomonadota, both scarce in our Lab mice (Table S4A), and genera shared between lab and wild mice made up most of the core community [16]. By contrast, the skin bacteria of “wildlings,” C57BL/6 mice born to wild mothers, resembled those of wild mice and differed from those of laboratory mice [71]. Such discrepancies are arguably unsurprising: even our cohorts from a single vendor carried distinct communities, so colonies sourced and reared under different conditions are likely to differ further. Both studies also sampled excised ears, whereas we swabbed the ear pinnae. Moreover, wildlings are exposed to wild-mouse microbes from birth, whereas our mice encountered outdoor microbes as young adults with established skin communities.

Future studies can build on this in three ways. First, concurrent sampling of soil, plants, and other environmental substrates alongside the skin would trace where incoming microbes originate. Second, tracking rewilded cohorts over longer periods and sampling multiple body sites in parallel would help disentangle the relative contributions of host and environmental factors to microbial community assembly. Finally, manipulating resident communities and climate in the lab before release, and comparing rewilded mice with wildlings, would test how prior communities, climate, and age at exposure shape the establishment of incoming microbes. In sum, the skin of a laboratory mouse shows its own history – the colony it came from, the facility that housed it, and, when released outdoors, the soil it burrowed through and the plants it foraged on. The mouse skin microbiome is therefore highly context dependent, highlighting the importance of incorporating the exposome for a thorough understanding of the holobiont.

## DATA AVAILABILITY

ASV count tables, taxonomy, sample metadata and the R code for the statistical analyses are available at https://github.com/changseokyoon/rewilding-skin-microbiome.

## ACKNOWLEDGEMENTS

We thank W. Craigens and C. Hansen for excellent assistance in the field. We also thank the Laboratory Animal Resources staff for animal care support. This work was supported by NSF grant DEB-2153923 and NIH grant 1R34NS138066-01 to A.L.G., and research support from the State of New Jersey. A.L.G. and S. Chang were supported by Center for Health and Wellbeing, Princeton University. Sequencing was carried out by the National Institutes of Health Intramural Sequencing Center Comparative Sequencing Program. This work utilized the computational resources of the NIH HPC Biowulf cluster (https://hpc.nih.gov). This research was supported by the Intramural Research Program of the National Human Genome Research Institute, National Institutes of Health. The findings and conclusions presented in this paper are those of the authors and do not necessarily reflect the views of the NIH or the U.S. Department of Health and Human Services. Large language model (LLM) Claude (Anthropic, CA, USA) was used to edit text for grammar and develop and refine the code for bioinformatics analyses. The authors then reviewed and edited all LLM-produced content and take full responsibility for the content of this publication.

## AUTHOR CONTRIBUTIONS

S. Chang, M.J.L., J.K., S.N., J.A.S. and A.L.G. designed the study. S. Chang, D.C.v.O., N.W., P.S., J.L., Z.W., A.C., J.H., and C.L. collected the data in the field. C.D. and Q.C. performed the laboratory work, including DNA extraction and library preparation. S. Conlan developed the sequence-processing pipeline and performed the sequence analysis. S. Chang ran the statistical tests and analyzed the data. S. Chang, J.A.S. and A.L.G. drafted the manuscript.

## ETHICS STATEMENT

All animal procedures were approved by the Princeton University IACUC (protocol #1982).

## Supplementary Information

### Supplementary Methods

#### S1. Acclimation and Rewilding

The acclimated vivarium followed a 15-h light/9-h dark cycle (lights on at 5:30 and off at 20:30), and the temperature was kept at 28 °C ± 3 °C during the day and 21 °C ± 3 °C during the night.

Each outdoor enclosure measures approximately 180 m² and is surrounded by 1.5 m high zinc-iron fencing, extending >80 cm below ground to prevent escape by burrowing. It contains a ∼5 m² wooden hut constructed from wooden planks with a zinc-iron roof. We housed 10-16 mice per enclosure. To deter entry of other animals and potential predators, we installed electrified wires around the perimeter of the enclosures and placed aluminum pie plates suspended from fishing line. Two water bottles were provided inside each hut, and standard mouse chow (PicoLab Rodent Diet 20) was supplied in a hopper within 2 m of the hut. All animal work was approved by Princeton IACUC (#1982).

#### S2. DNA Extraction, PCR amplification, and sequencing

Negative controls consisted of swabs from air, water, scissors, clippers, and gloves taken with the same pre-moistened swabs (MasterPure Yeast DNA Purification Kit MPY80200), and extraction blanks (“Prep Control”); the positive controls were the ZymoBIOMICS mock communities (D6306) for 16S and a fungal mock community for ITS1.

We extracted DNA from all samples and controls following methods described in Park et al., 2022 [1]. The swabs were incubated for 1 hour at 37°C with shaking in Yeast Cell Lysis Buffer (MasterPure Yeast DNA Purification Kit MPY80200 Epicentre, Madison, WI) supplemented with ReadyLyse Lysozyme Solution (R1802M, Epicentre, Madison, WI). We then mechanically disrupted bacterial and fungal cell walls with 5-mm steel beads in a TissueLyser (Qiagen, Hilden, Germany) at 30 Hz for 2 minutes, and lysis was completed by a further 30 minutes at 65°C. We removed proteins with MPC Protein Precipitation Reagent (MasterPure kit MPY80200), and DNA was purified from the remaining supernatant with the PureLink Genomic DNA Kit (Invitrogen, Carlsbad, CA). DNA was eluted in DNA-Free PCR Water (MoBio, Carlsbad, CA).

We amplified the 16S ribosomal RNA V1-V3 region for bacteria, using 27F (AGAGTTTGATCCTGGCTCAG) and 534R (ATTACCGCGGCTGCTGG) primers. Each 20 µl reaction contained 2 µl PCR buffer, 0.15 µl AccuPrime Taq (Invitrogen, Carlsbad, CA), 4 pmol of each primer, 2 µl sample DNA and DNA-Free PCR water. Cycling consisted of 30 cycles of 95°C for 20 seconds, 56°C for 30 seconds, and 72°C for 5 minutes. We amplified the ITS1 region with primers 18S-F (5’-GTAAAAGTCGTAACAAGGTTTC) and 5.8S-1R (5’-GTTCAAAGAYTCGATGATTCAC). Each 25 µl reaction contained 2.5 µl 10X PCR Buffer, 4 µl dNTP Mix, 0.2 µl AccuPrime Taq (Invitrogen, Carlsbad, CA), 1 µl 18S-F (10 µM), 1 µl 5.8S-1R (10 µM), 13.75 µl PCR Water (MoBio), and 2.5 µl sample DNA, and was run for 30 cycles. Amplicons from both reactions were cleaned with Agencourt AMPure XP beads (Beckman Coulter, Brea, CA), quantified with the Quant-iT dsDNA Kit (Invitrogen, Carlsbad, CA), pooled at approximately 10 ng DNA per sample, further purified with the MinElute PCR purification kit (Qiagen, Hilden, Germany), and sequenced on an Illumina MiSeq (amplicon concentration of each library in Table S1).

#### S3. DADA2 parameters

We used the DADA2 pipeline to infer the ASVs from sequencing data [2]. Primers were removed with cutadapt [3]; read-pair counts of the primer-trimmed FASTQ files are the “pre-filtering” values in Table S2. filterAndTrim used maxN = 0, truncQ = 2, rm.phix = TRUE throughout; 16S reads were truncated at 260 bp in both directions with maxEE = c(3, 5); ITS1 reads were not truncated (minLen = 50, maxEE = c(3, 7)). Error models were learned per sequencing run, ASVs inferred per sample (pool = FALSE), and pairs merged with minOverlap = 8 / maxMismatch = 1 (16S) or minOverlap = 12 / maxMismatch = 0 (ITS1). Run-level sequence tables were combined (mergeSequenceTables), chimeras removed (removeBimeraDenovo, consensus), and sequences restricted to 430–550 bp (16S) or 200–580 bp (ITS1).

#### S4. Taxonomy

We assigned the taxonomy by using assignTaxonomy with minBoot = 70 (Greengenes2 2024.09 [4]) or 65 (UNITE 10.0, 19.02.2025 [5]), tryRC = TRUE. For ASVs left unclassified at genus or species, we applied BLASTN (megablast) [6] against the NCBI 16S ribosomal RNA (RefSeq targeted loci) and ITS RefSeq Fungi type-material databases to every candidate ASV with the same rule: a hit was accepted at ≥99.0% identity over ≥80% of the query; where top hits spanned several genera no assignment was made, where they spanned several species of one genus only the genus was assigned, and existing classifier calls were never overwritten. Across all retained skin libraries (Pre-acclimation, Initial and Final), this reassigned 48 ASVs (13 bacterial, 35 fungal) and raised species-level assignment from 61.8% to 62.4% of bacterial reads and from 59.2% to 74.1% of fungal reads (means across libraries); ASVs with multi-genus or species-tied hits were left unchanged, and fungal ASV149 (*Chaetomium*), which matched 21 type sequences at ≥99%, was kept at genus level. Species names are used only to describe individual ASVs; statistical comparisons were made at the phylum, genus, or ASV level. Genus names follow GTDB as provided by Greengenes2 [7]: alphabetic suffixes marking GTDB splits of polyphyletic genera (*Bacteroides_H*, *Pseudomonas_E*) were retained as distinct genera, Greengenes2 numeric disambiguation identifiers (e.g. _319278) were removed and features sharing a genus name were summed, and phylum-level suffixes (*Bacillota_A*) were merged. Genera assigned by BLAST carry NCBI names and, where GTDB splits that genus, form their own unsuffixed bin. Metadata, taxonomic information, and ASV tables were assembled into phyloseq objects [8].

#### S5. Filtering and datasets

Bacteria: We removed ASVs not assigned to Bacteria/Archaea, chloroplasts (class) and mitochondria (family), and ASVs without a phylum. After taxonomic assignment, all ASVs assigned to genus JC017 (Greengenes2 2024.09; 18 in the retained skin libraries) were removed as off-target plastid amplicons. Fungi: We removed ASVs not assigned to kingdom Fungi, plus ASVs classified only to kingdom (303 in the skin libraries), the most abundant of which BLAST (core_nt) identified as cereal 18S rRNA (*Triticum aestivum*, *T. spelta*, *Secale cereale*, *Elymus* spp.) at 99–100% identity (off-target dietary plant amplicons). Rare ASVs with ≤10 reads in every sample were removed. We used decontam [9] (prevalence method, threshold 0.1, batch = sequencing year) to identify reagent contaminants, using the extraction blanks as negatives, and removed them. Libraries with <1,000 reads of the target kingdom were discarded. Table S2 gives libraries sequenced and retained, ASVs and reads before and after filtering (skin: 93 16S and 77 ITS1 libraries, of which 7 and 12 are Cohort B Pre-acclimation). Because depth remained associated with composition after filtering (PERMANOVA on log_10_ depth), we used the depth as covariate for downstream analyses, as recommended for denoised amplicon data [10].

#### S6. Relative abundance and beta GLMMs

Figures 2A and 4A color the phyla with mean relative abundance >5% across all samples (ranked by total reads over all Initial and Final skin samples); within each phylum the three most abundant genera at the Final timepoint in Rewilded and Lab mice are shown (a genus among the top three in both groups is shown in the Lab block and marked with an asterisk), the rest are pooled as “Other”, and *Akkermansia* and *Mucor* from the remaining phyla have their own colors (microshades 1.13 [11]); Figures S1A and S5A use the same color schemes. Tables S3 and S7 list genera whose mean relative abundance reached ≥1% in at least one group × timepoint combination (cohorts pooled), as cohort means and per mouse; ASVs without a genus call are retained as “Unclassified <FINEST rank>”, *incertae sedis* placeholders count as unassigned. Beta GLMMs (glmmTMB, beta family, logit link [12]): y ∼ group × timepoint + cohort + log_10_ depth (mean-centered) + (1 | cage) + (1 | mouse), with proportions displaced from 0 and 1 by ε = 5 × 10⁻⁷. Marginal means average over cohort with equal weights at the mean depth; fold change is the ratio of back-transformed means, the odds ratio the logit-scale contrast with Wald 95% CI; the interaction is the ratio of the Final/Initial odds ratios of Rewilded versus Lab (emmeans interaction contrast). Cohort-specific estimates (Tables S4B, S8B) come from a separate group × timepoint × cohort model with the same covariates and random effects.

#### S7. ALDEx2

We used ALDEx2 [13] to quantify genus-level differences between Rewilded and Lab mice to identify Rewilded-enriched and Lab-enriched genera, if any. Genus-agglomerated, unrarefied counts of Final-timepoint samples were converted to centered log-ratios over 1,000 Monte-Carlo Dirichlet instances (aldex.clr, denom = “all”, seed 42) and tested with aldex.glm on the design ∼ group + cohort (Lab reference). Coefficients and p-values are averaged over instances and adjusted by Holm (aldex.glm default). Across ten additional Monte-Carlo seeds, the reported sets were unchanged except for genera at the significance threshold (adjusted p ≈ 0.05): *COE1* (shown in Figure S1C) and, not shown with the reported seed, *Staphylococcus* (Figure 2B comparison), *Moesziomyces* (Figure 4B comparison), and *Faecalibaculum* (Figure S1B comparison). For the comparisons between cohorts, all Initial samples (Figure S1B) or the Rewilded Final samples (Figures S1C and S5B; n = 10, 6, and 8 mice in Cohorts A, B, and C for bacteria and 10, 6, and 6 for fungi) were modeled with cohort as the only predictor, the three pairwise contrasts were taken from two parameterizations (reference Cohort B; reference Cohort C) of the same instances, and genera significant in at least one contrast are shown. No fungal genus differed between cohorts at the Initial timepoint.

#### S8. Community composition

Robust centered log-ratio (rCLR) [14] was applied (vegan::decostand) to ASVs present in ≥5% of samples and Euclidean distance taken on the transformed matrix; PCA by prcomp (centered, unscaled), with arrows joining each mouse’s Initial and Final samples. For bacteria, the within-mouse distance of mice with both libraries (20 Rewilded, 18 Lab) was modeled as displacement ∼ cohort + group + (1 | cage) (lmer, REML, Kenward-Roger F); the same model without the cage term is given for reference (Table S5A). For fungi, only 23 mice had both libraries (13 Rewilded, 10 Lab), so the within-mouse distance was instead compared between groups with a van Elteren test stratified by cohort (Table S9A) [15]. PERMANOVA (adonis2, by = “margin”, 999 permutations, seed 123 [16]) was run at each timepoint on log_10_ depth + cohort + group (main effects) and log_10_ depth + cohort × group (interaction). Because groups were assigned within cages, p-values for depth, group and cohort × group were obtained with permutations restricted within cage (permute::how(blocks = cage)); cohort is constant within a cage and keeps free permutations. For fungi, Figure 5B shows the Final timepoint only (too few Initial libraries); both timepoints are in Table S9B.

Dispersion (betadisper, Final timepoint; Tables S5C and S9C [17]). Each sample’s distance to its group centroid was computed in two ways: (1) against one centroid per environmental group and (2) against one centroid per environmental group within each cohort. Both sets of distances were analyzed using a linear model, distance ∼ cohort + group fitted by least squares. We then calculated the partial F statistic for group, and its p-value was obtained from 99,999 random permutations of the group labels restricted within cage (permute::how(blocks=cage), seed 123), p = (b+1)/(m+1), where b is the number of permuted F values at least as large as the observed value and m the number of permutations. Group means are reported as cohort-adjusted marginal means (emmeans). For fungi, Cohort A was excluded from the dispersion analysis because only three Lab mice yielded an ITS1 library at the Final timepoint.

#### S9. Alpha diversity

Indices were computed per sample from unrarefied counts (phyloseq::estimate_richness). Gini-Simpson was modeled on the logit scale after displacing values from 0 and 1 by 10⁻⁶; its marginal means are back-transformed and its contrasts are log-odds differences. Models: index ∼ group × timepoint + cohort + log_10_ depth + (1 | cage) + (1 | mouse), REML, Kenward-Roger df (pbkrtest); marginal means at equal cohort weights and mean depth; the group × timepoint interaction by type-III F test. Cohort-specific Initial-to-Final changes (Figures S2C, S6C; Tables S6B, S10C) come from the same model with a group × timepoint × cohort interaction. The six Final – Initial contrasts were Benjamini-Hochberg-adjusted; whether the change differed among cohorts was tested by the Kenward-Roger F test of the three-way term. Among Rewilded mice at the Final timepoint, fungal Shannon diversity was compared across cohorts by one-way ANOVA and related to *Wallemia* relative abundance by Pearson correlation with a Fisher-z 95% CI (Table S10D–E). For Cohort B (Figures S2D, S6D), Shannon diversity of facility swabs (all mice at Week −3 and Initial; Lab mice at Final) was modeled as Shannon ∼ timepoint + log_10_ depth + (1 | mouse), without a cage term because only six cages were available, with Benjamini-Hochberg-adjusted pairwise contrasts; results were checked with an aligned-rank-transform mixed model (ARTool) and contrasts on which the two tests disagree are marked.

#### S10. Rewilded-exclusive ASVs

Presence is ≥10 reads and ≥0.01% of the sample. Shared exclusive ASVs: present in ≥2 Rewilded mice of every cohort and absent from all Initial samples and from all Lab samples at the Final timepoint (Figures 3D, 5D); per-cohort mean relative abundance averages all of that cohort’s Rewilded Final samples, zeros included, shown in classes <1%, 1–3%, >3%. Cohort-specific exclusive sets (Figures S4B, S8B): present in ≥50% of that cohort’s Rewilded mice and absent from all of that cohort’s Initial samples and Final Lab samples. The community share carried by a set is the summed relative abundance of its ASVs in a mouse’s Final sample (Figures S4, S8).

#### S11. Analyzing putative sources of bacteria and fungi

Samples: To identify putative sources of skin taxa, we compared skin ASVs with those of environmental samples from the enclosure and oral swabs of Rewilded mice. Environmental samples included (1) plant leaves, which include two samples collected inside the enclosure in 2024 and (2) soil, one collected inside and the other outside the enclosure in 2021. Oral swabs were taken in 2025 from 9 Rewilded mice that were not part of this experiment. Leaves and oral swabs were processed together with the skin samples, while soil was sequenced in a separate, previous run (bacteria only). Environmental and oral libraries with <1,000 reads were excluded, which removed both plant leaf 16S libraries. This left six oral 16S libraries and three oral ITS1 libraries, two soil 16S libraries, and two plant leaf ITS1 libraries (Table S2).

ASV presence: We considered an ASV to be present in a library when it had ≥10 reads and those reads made up ≥0.01% of the library’s reads. ASVs were matched between skin and reference libraries by exact sequence and were called shared if present in at least one reference library (oral, soil, or plant leaf) and at least one Rewilded skin library at the Final timepoint.

Selection: For oral swabs and plant leaves, we show the Rewilded-exclusive ASVs (Figures 3D, 5D) that were shared with those samples. No bacterial Rewilded-exclusive ASV was present in the soil. Thus, we instead show ASVs classified as *Nocardioides_A baekrokdamisoli,* from a Rewilded-enriched genus (Figure 2B), that were shared between soil and Rewilded mouse skin and absent from all Lab skin libraries.

Literature sources (Table S11): For each Rewilded-enriched genus (Figures 2B, 4B) and each genus containing a Rewilded-exclusive ASV shared across cohorts (Figures 3D, 5D), we searched the published literature for reported isolation sources and characteristics, using species descriptions and taxonomic revisions where available. Entries describe where members of these genera have been found previously and do not establish the origin of the ASVs in this study.

#### S12. Software

Analyses were run in R 4.5.3 (package versions: DADA2 1.38.0; decontam 1.30.0; phyloseq 1.54.2; vegan 2.7-6; permute 0.9-10; lme4 2.0.1; lmerTest 3.2-1; pbkrtest 0.5.5; emmeans 2.0.4; glmmTMB 1.1.14; ALDEx2 1.42.0; microshades 1.13; ARTool 0.11.2; Biostrings 2.78.0). BLASTN (megablast) searches used BLAST+ 2.17.0 against local copies of the NCBI 16S ribosomal RNA and ITS RefSeq Fungi type-material databases (downloaded 9 September 2026) and, to screen kingdom-only ITS ASVs for off-target sequences, NCBI web BLAST against core_nt.

### Supplementary Figures

**Figure S1.**
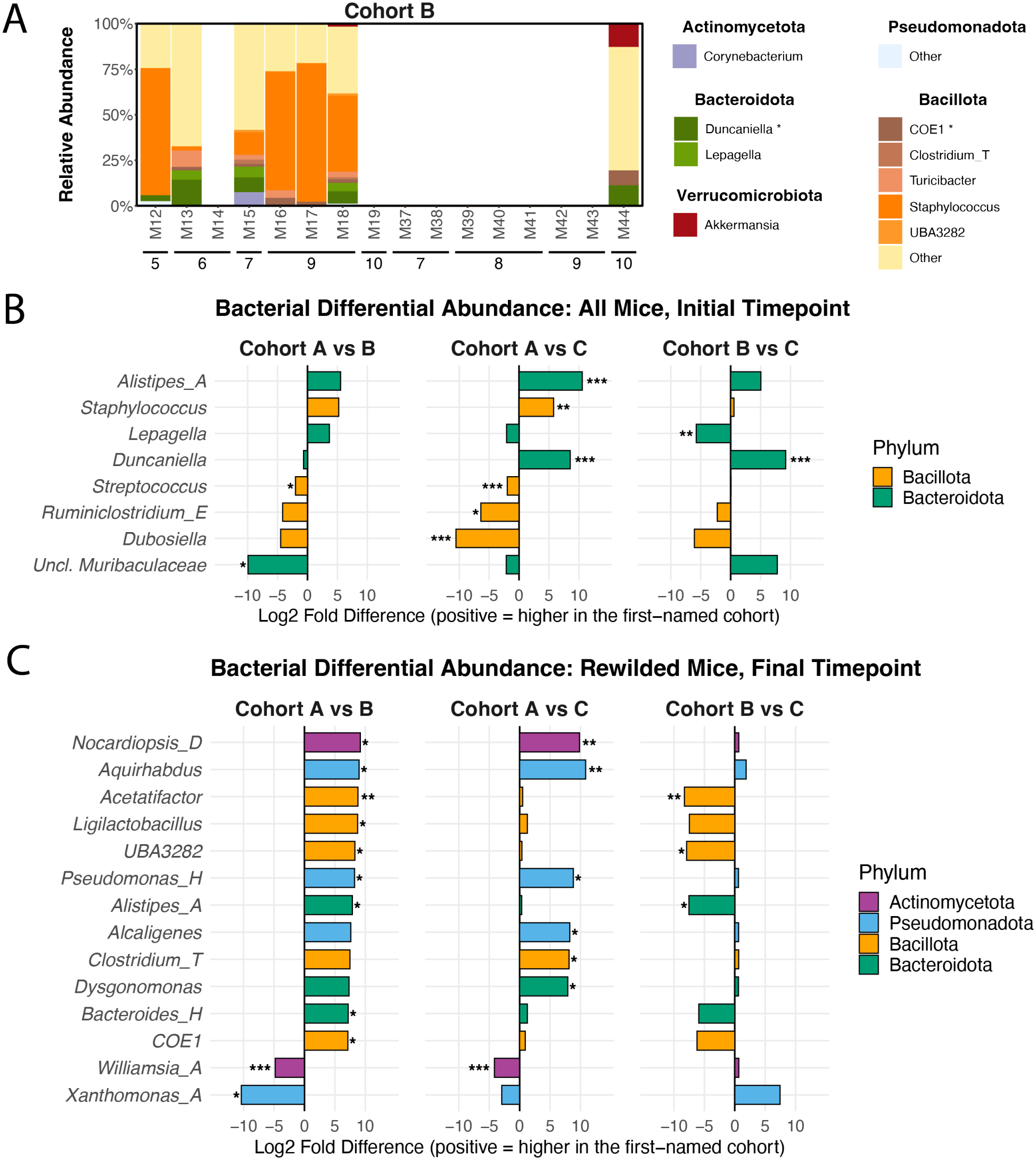
Bacterial composition of Cohort B at Pre-acclimation and differential abundance analysis between cohorts. (A) Bacterial genus-level relative abundances of Cohort B at Pre-acclimation (n = 7). Colors are those of Figure 2A. Columns are individual mice, with cage numbers below; empty columns are mice without a usable library. (B,C) Differentially abundant bacterial genera between cohorts (B) in all mice at the Initial timepoint, when all mice were still in the lab (n = 19, 7, and 14 in Cohorts A, B, and C) and (C) in Rewilded mice at the Final timepoint (n = 10, 6, and 8). Bars show log2 fold differences from ALDEx2 (Supplementary Methods S7); a positive value indicates that the genus was more abundant in the first-named cohort. Genera significant in at least one comparison are shown, and asterisks mark the comparisons that were significant (Holm-adjusted * p < 0.05, ** p < 0.01, *** p < 0.001).

**Figure S2.**
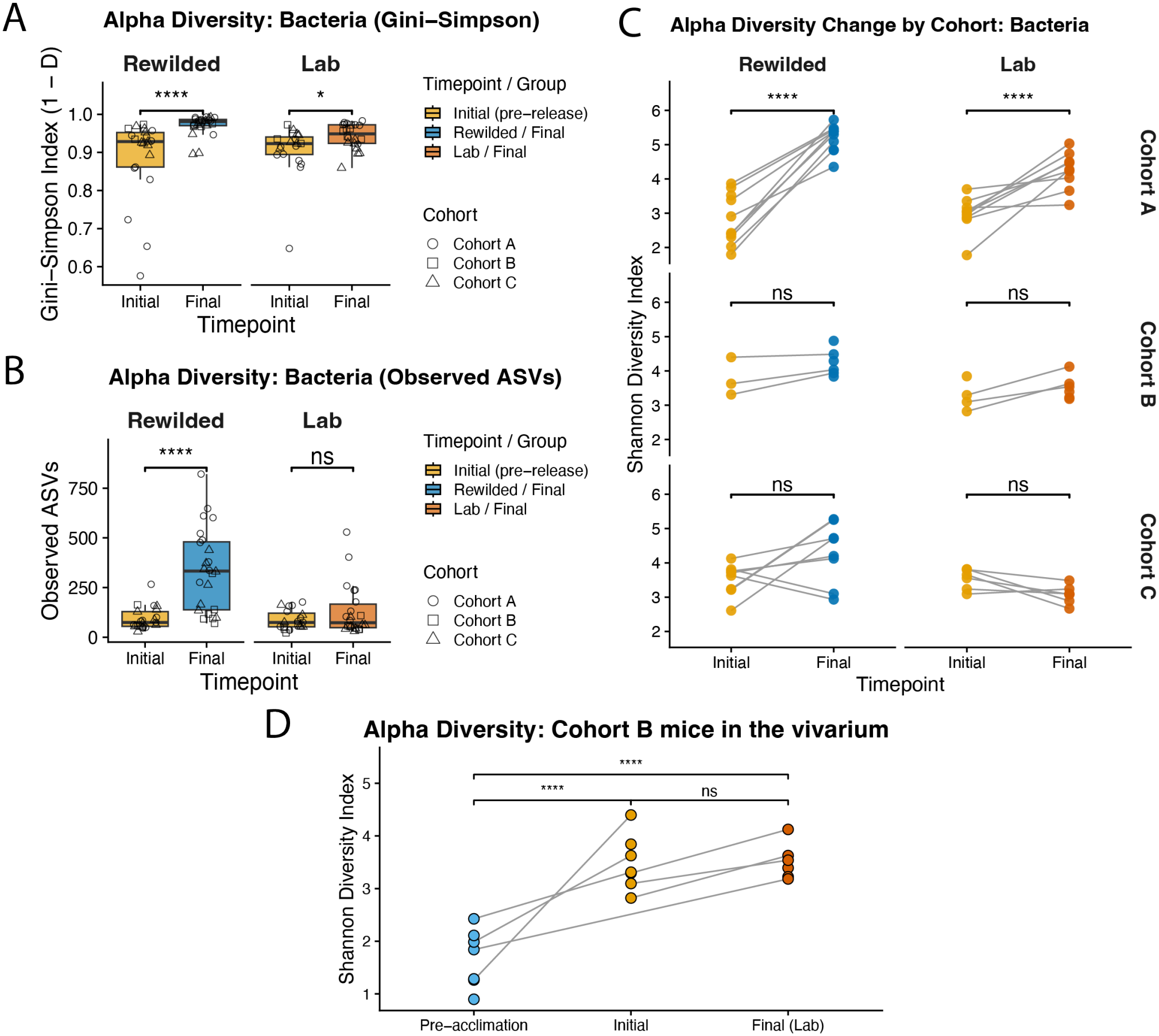
Bacterial alpha diversity overall increases with rewilding when measured with different indices. (A,B) Bacterial alpha diversity measured by (A) Gini-Simpson index and (B) observed ASVs. Brackets give Initial-to-Final contrasts of cohort-adjusted estimated marginal means from a linear mixed model with environmental group, timepoint, their interaction, cohort and log_10_ read depth as fixed effects and cage and mouse as random intercepts (Kenward–Roger df; Benjamini–Hochberg adjustment across the four planned contrasts; ns p > 0.05, * p < 0.05, **** p < 0.0001; Table S6A). (C) Bacterial Shannon diversity of individual mice at the Initial and Final timepoints, faceted by cohort and environmental group. Lines connect samples from the same individual at Initial and Final timepoints. Comparisons were made using estimated marginal means of a linear mixed-effects model with log_10_ read depth and group × timepoint × cohort interaction as fixed effects and cage and mouse as random intercepts (REML, Kenward-Roger df); p-values are Benjamini-Hochberg-adjusted across six contrasts (ns p > 0.05, **** p < 0.0001; Table S6B) (D) Bacterial Shannon diversity of Cohort B mice sampled in the lab: all mice at Pre-acclimation (Week −3, n = 7), and at the Initial timepoint (Week −1, n = 7), and Lab mice only at the Final timepoint (Week 4, n = 6). Brackets give Benjamini-Hochberg-adjusted pairwise contrasts from a linear mixed model (Supplementary Methods S9; ns p > 0.05, **** p < 0.0001).

**Figure S3.**
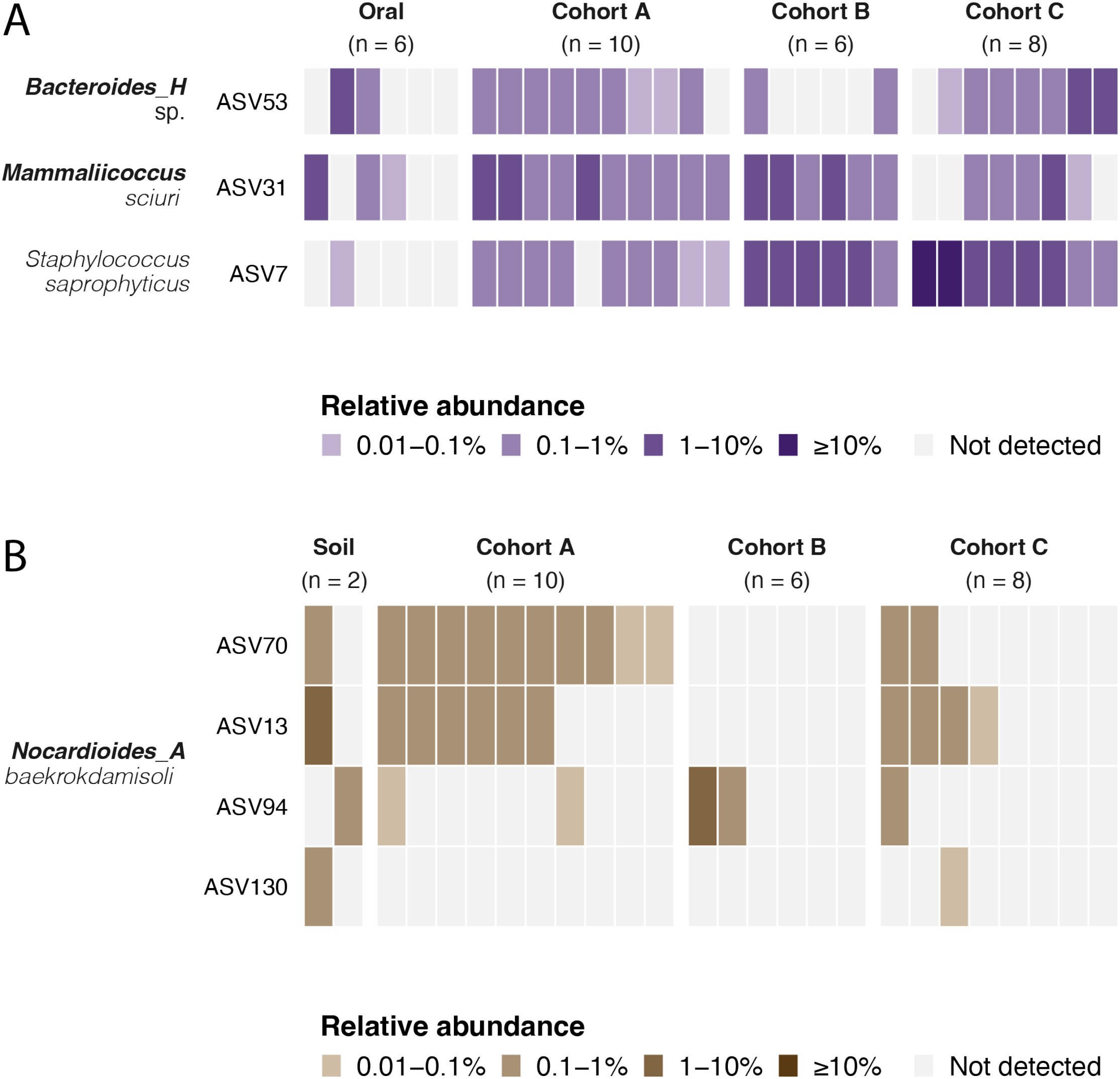
Bacterial skin ASVs shared with the oral cavity and soil. (A) Rewilded-exclusive bacterial ASVs (Figure 3D) that were also present in oral swabs of Rewilded mice (n = 6; mice not part of our skin cohorts). (B) ASVs classified as *Nocardioides_A baekrokdamisoli* that were detected in both soil (two samples collected in 2021, one inside and one outside the enclosure) and Rewilded skin, and in no Lab skin sample. Color shows the relative abundance of the ASV in that library; light gray indicates that it was not detected (<10 reads or <0.01% of reads). Names in bold are Rewilded-enriched genera (Figure 2B).

**Figure S4.**
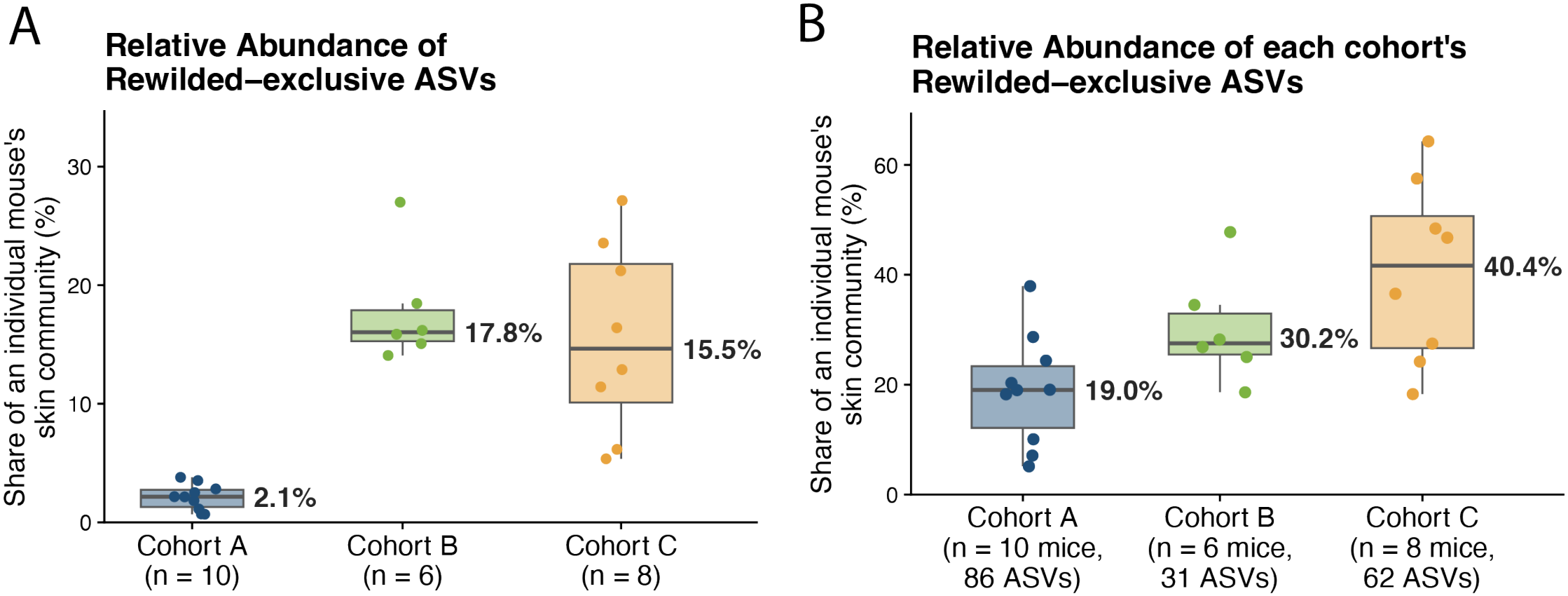
Share of bacterial Rewilded-exclusive ASVs varies by cohort. (A) Relative abundance of shared bacterial Rewilded-exclusive ASVs from Figure 3D. Shared Rewilded-exclusive ASVs were more abundant in Cohorts B and C relative to Cohort A. Points are individual Rewilded mice at the Final timepoint; boxes show the median and interquartile range, and printed values are cohort means. (B) Relative abundance of cohort-specific bacterial Rewilded-exclusive ASVs, plotted as in (A). The same rules were applied as in (A), except that exclusivity was determined within each cohort and the ASV had to be present in ≥50% of that cohort’s Rewilded mice. Cohort A had the most cohort-specific Rewilded-exclusive ASVs, but they made up the smallest share of the community.

**Figure S5.**
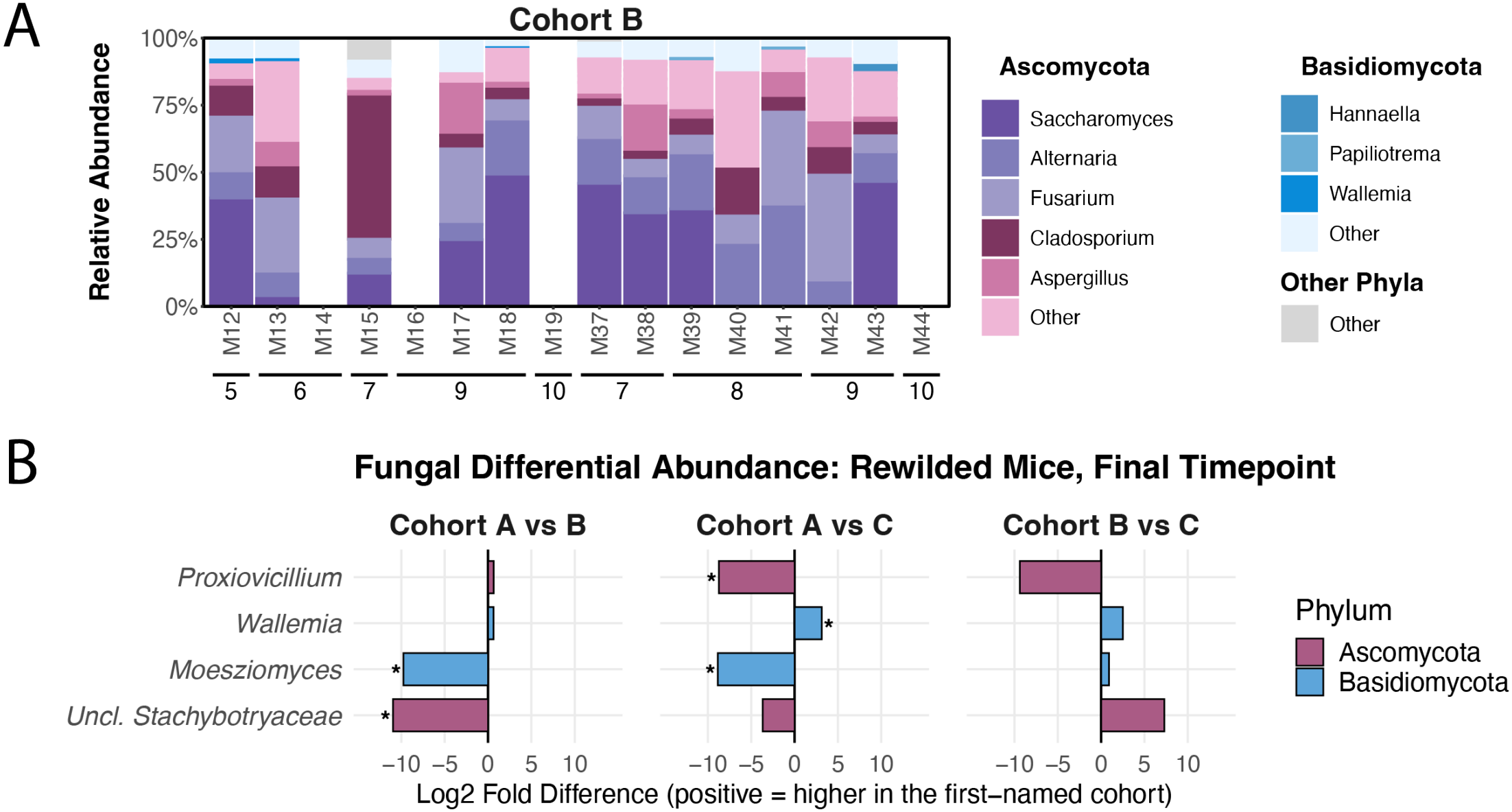
Fungal composition of Cohort B at Pre-acclimation and differential abundance analysis between cohorts. (A) Fungal genus-level relative abundances of Cohort B at Pre-acclimation (n = 12). Colors are those of Figure 4A. Columns are individual mice, with cage numbers below; empty columns are mice without a usable library. (B) Differentially abundant fungal genera between cohorts in Rewilded mice at the Final timepoint (n = 10, 6, and 6 in Cohorts A, B, and C). Bars show log2 fold differences from ALDEx2 (Supplementary Methods S7); a positive value indicates that the genus was more abundant in the first-named cohort. Genera significant in at least one comparison are shown, and asterisks mark the comparisons that were significant (Holm-adjusted * p < 0.05, ** p < 0.01, *** p < 0.001).

**Figure S6.**
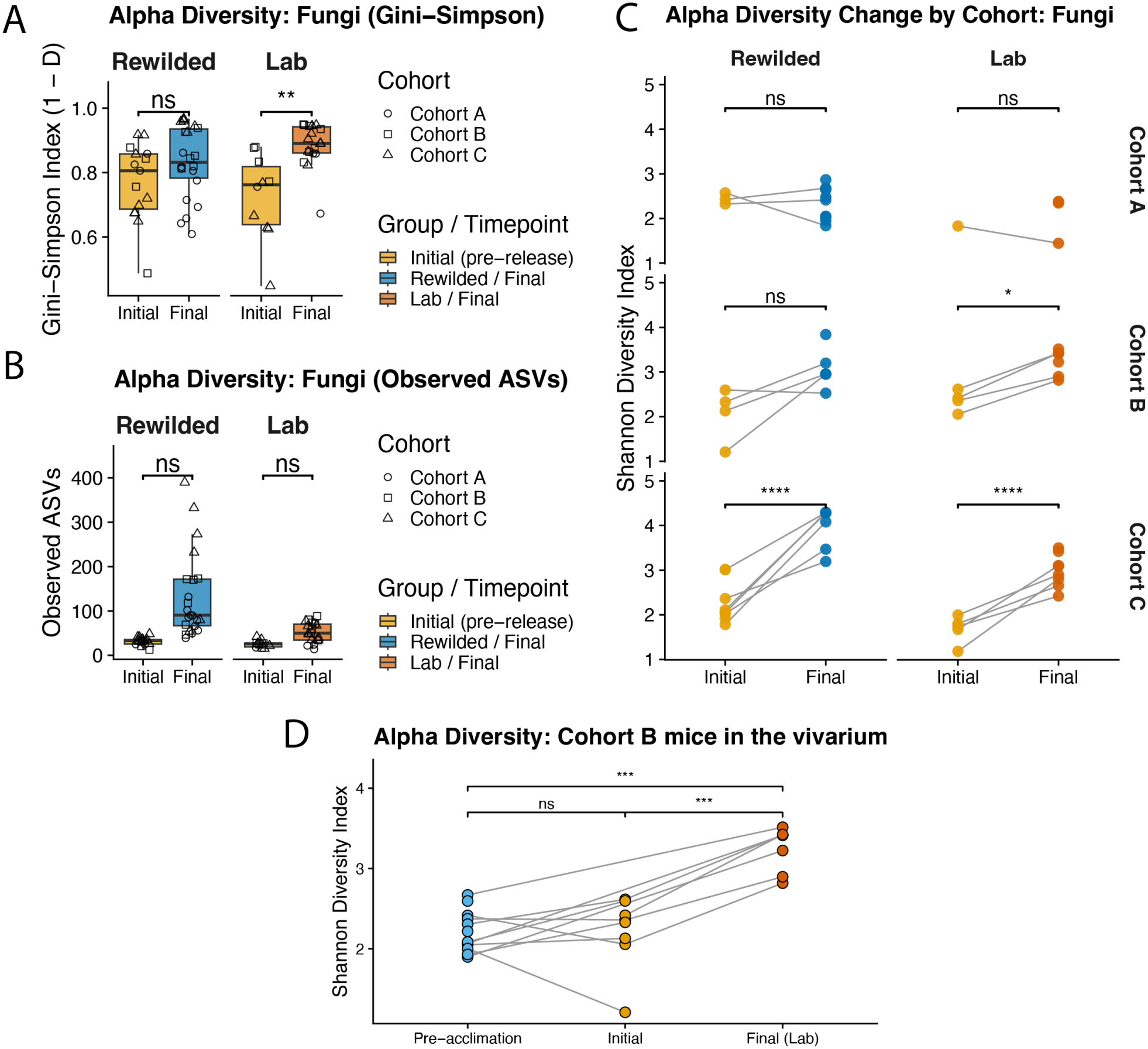
Fungal alpha diversity slightly increases at the Final timepoint, with cohort dependencies. (A,B) Fungal alpha diversity measured by (A) Gini-Simpson index and (B) observed ASVs. Brackets give Initial-to-Final contrasts of cohort-adjusted estimated marginal means from a linear mixed model with environmental group, timepoint, their interaction, cohort and log_10_ read depth as fixed effects and cage and mouse as random intercepts (Kenward–Roger df; Benjamini–Hochberg adjustment across the four planned contrasts; ns p > 0.05, ** p < 0.01; Table S10A). (C) Fungal Shannon diversity of individual mice at the Initial and Final timepoints, faceted by cohort and environmental group. Lines connect samples from the same individual at Initial and Final timepoints. Comparisons were made using estimated marginal means of a linear mixed-effects model with log_10_ read depth and group × timepoint × cohort interaction as fixed effects and cage and mouse as random intercepts (REML, Kenward-Roger df); p-values are Benjamini-Hochberg-adjusted across six contrasts (ns p > 0.05, * p < 0.05, **** p < 0.0001; Table S10C) (D) Fungal Shannon diversity of Cohort B mice sampled in the lab: all mice at Pre-acclimation (Week −3, n = 12), and at the Initial timepoint (Week −1, n = 8), and Lab mice only at the Final timepoint (Week 4, n = 7). Brackets give Benjamini-Hochberg-adjusted pairwise contrasts from a linear mixed model (Supplementary Methods S9; ns p > 0.05, *** p < 0.001).

**Figure S7.**
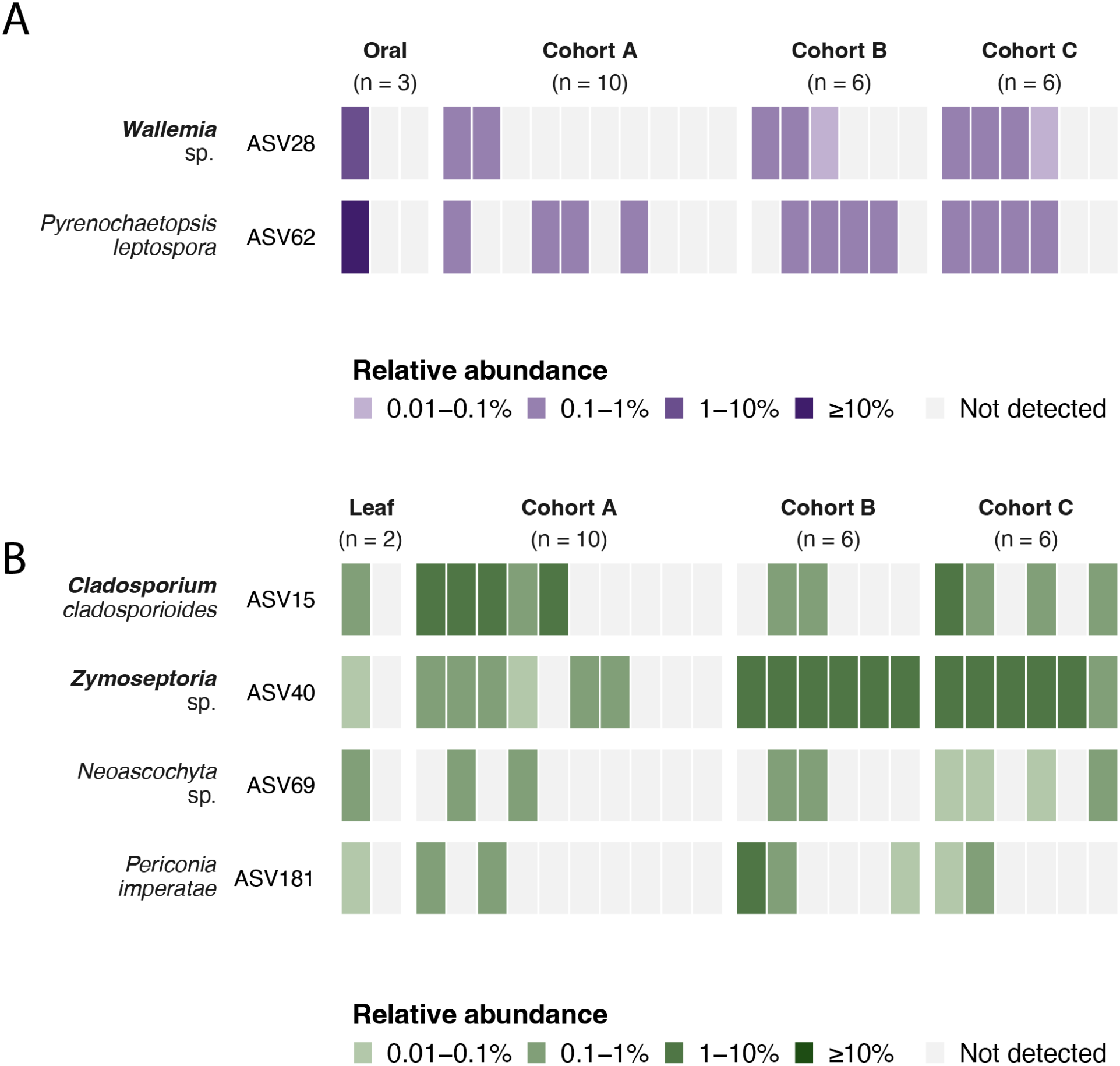
Fungal skin ASVs shared with the oral cavity and plant leaves. (A) Rewilded-exclusive fungal ASVs (Figure 5D) that were also present in oral swabs of Rewilded mice (n = 3; mice not part of our skin cohorts) or (B) plant leaves collected in the enclosure in 2024 (n = 2; poison ivy and a legume). Color shows the relative abundance of the ASV in that library; light gray indicates that it was not detected (<10 reads or <0.01% of reads). Names in bold are Rewilded-enriched genera (Figure 4B).

**Figure S8.**
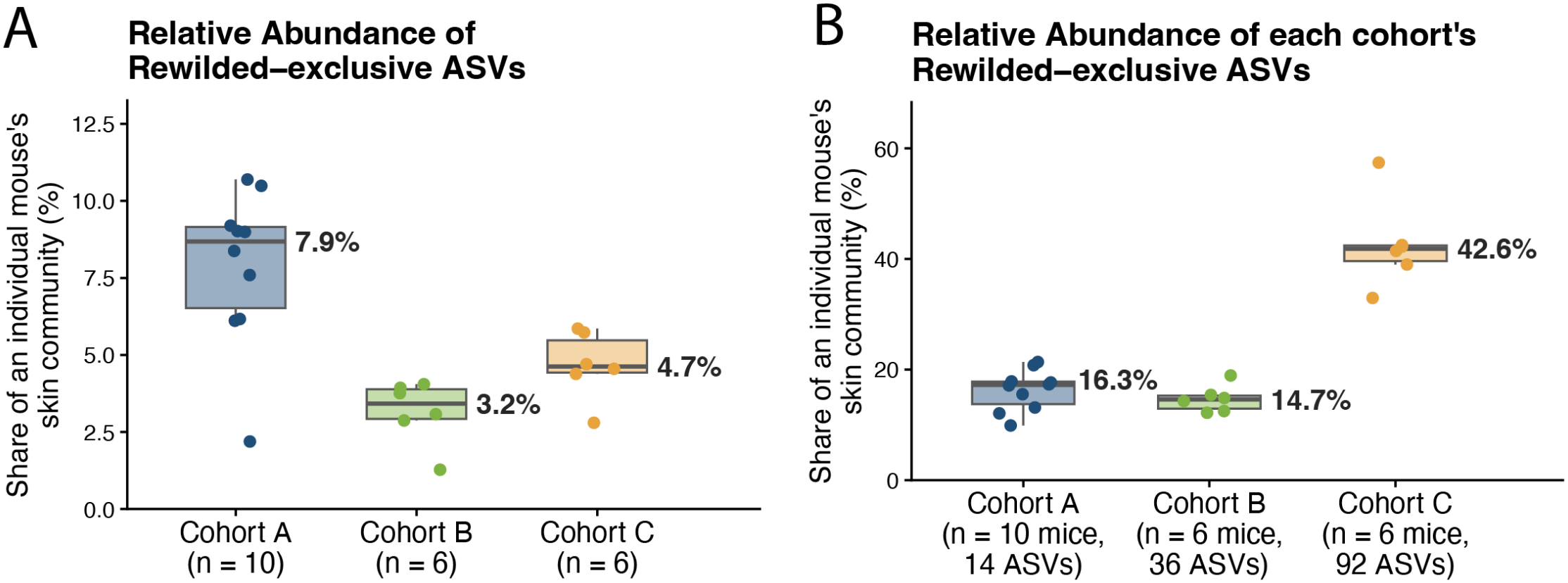
Share of fungal Rewilded-exclusive ASVs varies by cohort. (A) Relative abundance of shared fungal Rewilded-exclusive ASVs from Figure 5D. Shared Rewilded-exclusive ASVs were more abundant in Cohort A than in Cohorts B and C. Points are individual Rewilded mice at the Final timepoint; boxes show the median and interquartile range, and printed values are cohort means. (B) Relative abundance of cohort-specific fungal Rewilded-exclusive ASVs, plotted as in (A). The same rules were applied as in (A), except that exclusivity was determined within each cohort and the ASV had to be present in ≥50% of that cohort’s Rewilded mice. Cohort C had the most cohort-specific Rewilded-exclusive ASVs, and they made up the largest share of the community.

